# Liquid-flow laser capture microdissection enables deep proteomic analysis of archival tissue

**DOI:** 10.64898/2026.12.07.771818

**Authors:** Nicolai Dorka, Katrin Schmitt, Emily L. Meyer, Emma Lundberg

## Abstract

Resolving the molecular composition of image-defined tissue regions can greatly increase our understanding of disease. Such regions are isolated with laser capture microdissection, but gravity-based collection is sensitive to static charge and airflow. Collection follows imaging, annotation, and dissection, often on separate instruments and software. Here we introduce Eluflow, which runs these steps on one instrument. The workflow is built around a flow cell enclosing the section, with liquid flow carrying excised material to a multiwell plate. On a standard microdissection instrument, collection was 97% with the flow cell and 53% by gravity. Regions of about 40–50 cell equivalents isolated with Eluflow from formalin-fixed human spleen yielded a median of 2,556 protein groups, similar to 2,666 from standard microdissection. From a larger Eluflow-isolated region of about 100–130 cell equivalents, low-pass DNA sequencing gave a genome-wide copy-number profile. We believe Eluflow will ease molecular profiling of image-defined regions in archival tissue.

## Motivation

In UV laser capture microdissection, image-defined tissue regions are excised from thin polymer membrane slides for proteome measurement by mass spectrometry. The excised pieces drop by gravity into a vessel or are lifted by an adhesive cap. In gravity-based collection, static charge on the membrane and airflow around the instrument can stop released pieces from reaching the vessel. Countering the charge, or collecting by adhesive cap into multiwell plates, adds equipment and setup complexity. Imaging, image analysis, dissection, and sample preparation also run on separate instruments and software. We built a microfluidic flow cell that introduces a liquid support layer under the membrane, in which the tissue section is immersed. Upon release, liquid flow carries the excised tissue into a multiwell plate. This method of collection allowed us to build one instrument that images, dissects, and collects. One software environment operates the instrument and analyzes the images.

## Introduction

Measuring the unbiased proteome of a tissue region in depth can reveal disease mechanisms and therapeutic targets.^1^ In archived skin biopsies, cell-type-resolved proteomes of keratinocytes and infiltrating immune cells revealed an interferon signature that led to Janus kinase inhibition as a treatment for toxic epidermal necrolysis.^2^

Spatial omics methods measure molecules without removing them from their place in tissue. Imaging-based methods resolve single cells and subcellular structures, yet they detect only the proteins or transcripts targeted by a predefined panel of antibodies or probes. ^3,4,5,6,7^ Spatial transcriptomics needs no such panel and sequences thousands of genes across a whole section.^8,9,10^ mRNA, however, is an imperfect stand-in for the proteome, since its levels explain only part of the variation in protein abundance.^11^ Deep visual proteomics closes this gap by measuring the unbiased proteome of single cells and tissue regions selected in microscopy images.^12^ Selecting cells matters because tissue is a mixture of cell types in unknown proportions with bulk measurement discarding the location of each cell and therefore losing the signal of each single cell type.^13,14^ Deep visual proteomics avoids both problems in four steps. High-resolution microscopy first images stained tissue sections. Artificial-intelligence-driven image analysis then identifies the target cells. Laser capture microdissection (LCM) is used next to dissect the identified cells from the surrounding tissue. Ultrasensitive mass spectrometry finally measures the proteome of the collected cells.^12,15^ Each measurement can then be mapped back to its location in the tissue.^12,13^

LCM remains limited by specialized operation, cost, and fragile consumables.^13,14,16,17^ The tissue section is mounted on a thin polymer membrane after which a UV laser dissects along the outline of the selected tissue region and leaves the excised tissue intact.^18^ However, membranes can complicate immunostaining and the collection of the excised piece. Immunostaining of paraffin-embedded sections often requires antigen retrieval, during which the tissue can detach from the membrane.^19^ Further, retrieval at the standard temperature of 90 °C can also affect membrane integrity.^19^ During collection on common commercial platforms, excised contours drop by gravity across an air gap into a collection tube or plate below the slide.^20^ On other platforms, dissected contours stick to an adhesive cap and are later transferred to a different vessel for sample preparation.^21,22^ In a gravity-based collection workflow, the membrane can carry static charge, so charged pieces often stick to the slide instead of dropping into the collection tube. ^23^ Furthermore, airflow around the instrument can also deflect dissected pieces as they fall into the collection tube or plate.^24^ In a benchmark against gravity-based collection, adhesive-cap collection of single-cell contours has been reported to work without failure.^22^ The field also built other customized systems to improve the collection of laser-dissected material, such as laser pressure catapulting into liquid droplets and negative-pressure adsorption with reported collection rates above 85%.^25,26^ However, they collect into formats outside of the standard proteomic sample-preparation workflows.

The steps before collection are often split across separate instruments and software environments.^12,27^ Slide scanners or widefield microscopes image the stained section, in many workflows under a coverslip in mounting medium.^2,16,20,27^ The coverslip is removed and the section air-dried before dissection on the LCM instrument.^16,20^ Contours exported from image analysis are then realigned to the dried section through reference points.^2,16,20^ As they dry on the slide, tissue sections can shrink and deform unevenly.^28,29^ Three reference points constrain only an affine transformation, so contours drawn on the wet image can be misregistered wherever the deformation varies across the section.^2,20^ Moving contours between instruments and programs can require manual file transfer and matching of coordinate systems.^27^ One commercial system avoids the change of instrument by combining whole-slide scanning and LCM on the same microscope.^21^ In its published application note, target cells are still marked in a separate viewer program.^21^ Selecting cells by hand in LCM constrains throughput and often yields mixtures of cell types.^12^ The same manufacturer’s automated system collects into a dedicated 96-well plate. Each well of this plate contains an elastic silicone membrane. Samples on these membranes still require a final transfer onto a standard microplate.^30^

We developed Eluflow, an integrated deep spatial analysis platform built around hydrodynamic tissue collection in a microfluidic flow cell, to address these limitations. Here, a liquid support layer inside the flow cell stays in contact with the tissue section. The section can therefore be imaged and dissected in liquid, with no drying step in between. Upon release, the complete separation of a dissected contour from the surrounding membrane, the liquid carries the tissue material through the outlet into a standard 96-well plate. Liquid flow collection eliminates not only any air gap during imaging, dissection and collection, but also a collection stage or aperture below or above the slide. We therefore were able to integrate high resolution imaging and laser microdissection on one platform by mounting a small laser head on an inverted widefield microscope. The instrument finally combines imaging, image analysis, annotation, dissection, and collection (Figure 1). Its software environment operates the hardware, analyzes fluorescence images acquired through the attached flow cell, and generates dissection polygons without manual transfer of annotations between programs. The same software registers each contour against the stitched scan after the slide is removed and remounted, which keeps the annotations on their tissue regions.

**Figure 1.**
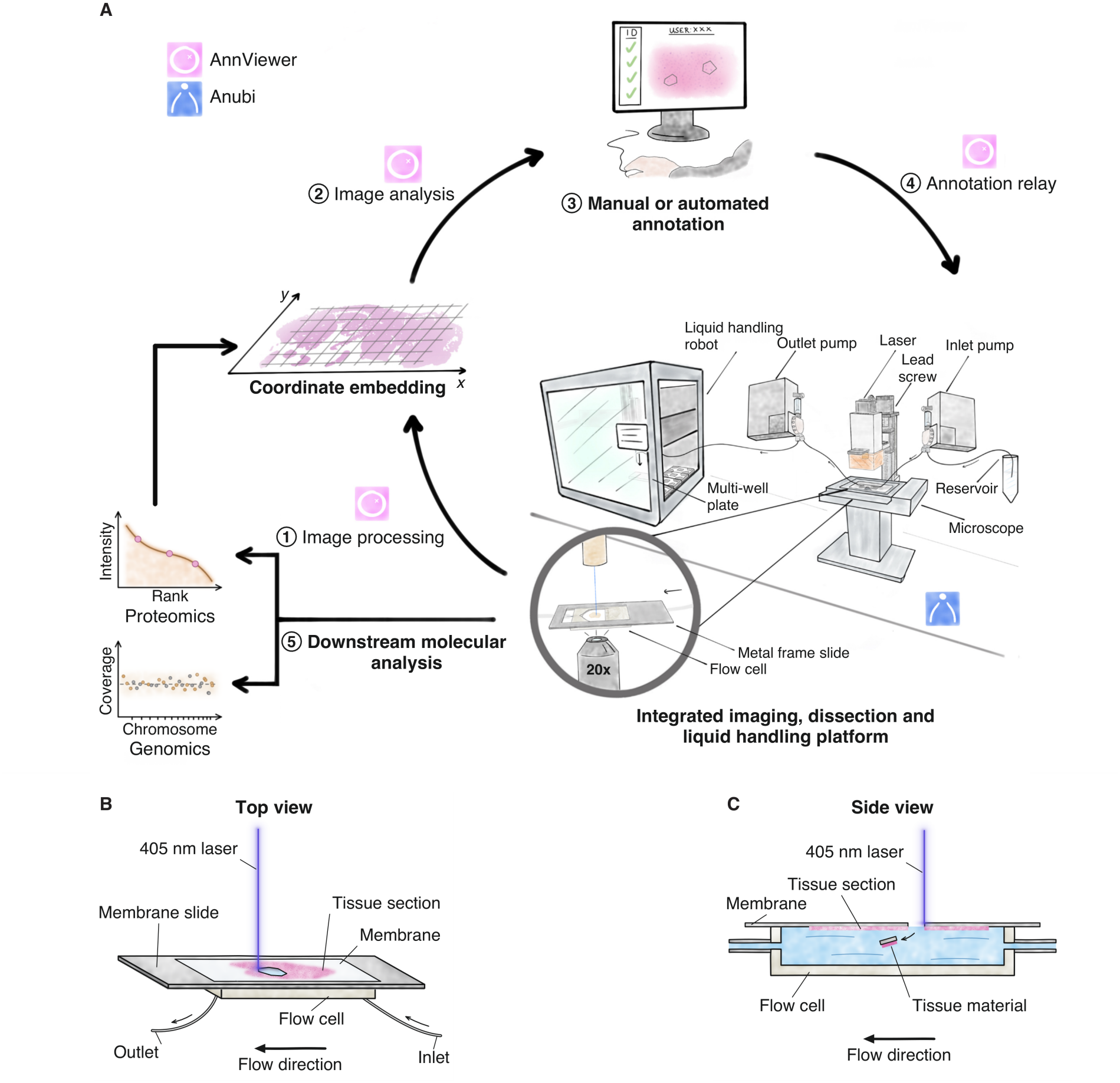
A liquid-filled flow cell enables imaging, laser capture microdissection, and collection on one instrument. **(A)** Overview of the workflow from tissue scan to molecular analysis. **(B)** Top view, in which a fixed 405 nm beam dissects the membrane-mounted tissue while liquid enters the flow cell and leaves through one outlet. **(C)** Side view, in which the excised fragment is released from the membrane ceiling into the flowing liquid. Panels B and C are schematic and not to scale.

To characterize the flow patterns in the collection chamber, we first tracked tracer particles in water through the flow cell chamber. We then quantified what the flow cell adds on a common commercial LCM instrument, where release and collection were both higher with liquid support. The final application ran on the Eluflow platform itself, on which isolates of about 40–50 cell equivalents from formalin-fixed paraffin-embedded (FFPE) human spleen reached a median proteome depth similar to that of reference samples from a standard gravity-based collection laser capture microdissection instrument.

## Results

### Eluflow integrates imaging, dissection, and sample collection

Hydrodynamic collection needs no collection stage below the slide, because liquid flow carries excised material to a multiwell plate on a liquid-handling robot. This setup enabled us to build an integrated platform prototype that combines tissue imaging and laser capture microdissection. We mounted a fixed-beam 405 nm laser on an inverted microscope equipped with a 20×/0.50 objective. A microfluidic flow cell is attached to the slide before imaging with the section scanned through the glass bottom of the chamber. After on-platform image analysis, polygon generation and transfer to the instrument software, the material is dissected and collected in a 96-well plate. Eluflow is driven by two custom software programs. The instrument software (Anubi) drives the microscope, the laser, syringe pumps, and the liquid-handling robot. A companion analysis program (AnnViewer) is used to analyze the image, to draw polygons by hand or generate them from a target stain by intensity thresholding, and to assign each polygon a well for collection (Figures 1A and 2). On the instrument, the operator opens AnnViewer from within Anubi. The two programs exchange data through one directory per scan, which stores the stitched images, the pixel-to-stage calibration, the polygons, and the collection record. AnnViewer writes all annotation output, including label masks, per-object tables, and polygons, in pixel coordinates of the stitched scan. When AnnViewer passes the polygons to Anubi, the stored calibration converts their vertices arithmetically to stage coordinates, with no image registration. Contours and assigned wells then load directly into Anubi. Anubi enters each dissected contour in the collection record with its destination well and status (Methods S1).

**Figure 2.**
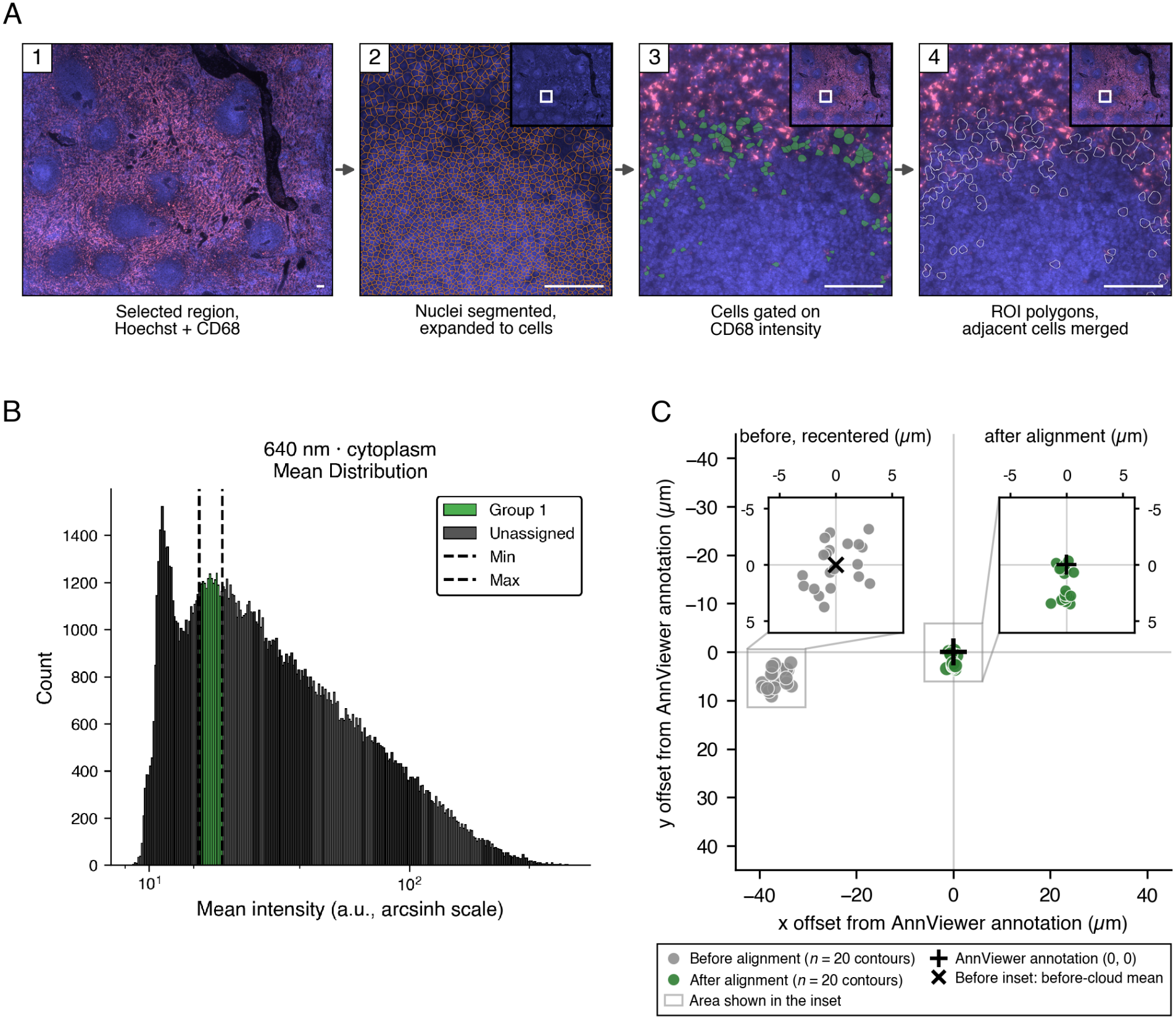
AnnViewer turns a stitched scan into polygons. Pre-dissection alignment recovers the annotated contour positions to within the radius of the Eluflow laser spot. **(A)** AnnViewer analysis of a region of a human spleen FFPE section. (1) Selected region, Hoechst (blue) and CD68 immunofluorescence (magenta). (2) Nuclei segmented and expanded to cell outlines (orange). (3) Cells gated on cytoplasmic CD68 intensity (green). (4) Processed region-of-interest (ROI) polygons with adjacent cells merged. Panels 2–4 show one magnified field, outlined in white on the overview at the top right of each. Scale bars, 100 µm. **(B)** Distribution of cytoplasmic CD68 intensity (mean per cell, 640 nm) on an arcsinh axis. Dashed lines mark the bounds of the gate (Min, Max). Green (Group 1), gated cells. Gray (unassigned), all other cells. a.u., arbitrary units. **(C)** Displacement of each laser contour from its AnnViewer annotation before (gray) and after (green) alignment. Each point is one contour. Insets magnify the boxed points at a shared ±6 µm scale. Inset before alignment is centered on the mean displacement (×). After alignment, 9 contours lay between −0.4 and 0.8 µm in y and 11 between 2.3 and 3.5 µm. *n* = 20 contours. See also Figure S1.

### Imaging, image analysis, and polygon generation

To generate polygons from a stain on the instrument, we built an image analysis pipeline in AnnViewer that runs locally and adapts the steps of PIPΣX.^27^ An operator can select a tissue region, process the image, segment nuclei, select cells by intensity thresholding, and finally generate and modify polygons. We analyzed a stitched formalin-fixed paraffin-embedded (FFPE) human spleen scan in AnnViewer (Figure 2A). A Cellpose-SAM model segmented 146,141 nuclei from the Hoechst channel in a region of the stitched scan. Signal intensity and morphology of the segmented nucleus and signal intensity of the marker staining can define a selection for polygon generation. To demonstrate intensity-based selection in AnnViewer, we gated cells on their cytoplasmic CD68 intensity and consolidated neighboring cells into editable polygons. We placed a narrow gate on the second peak of the cytoplasmic CD68 histogram, below its bright tail. The gate selected 16,237 cells, which line the edge of the white-pulp follicle in the magnified field (Figures 2A and 2B). Contour modification operators integrated in AnnViewer like dilation, smoothing, and merging of adjacent contours turned the selection into 4,759 polygons with a median area of 280.9 µm².

When the slide is removed and remounted, these polygons no longer match the stage coordinates, so we implemented an alignment step in which Anubi registers each contour against a reference render of the stitched scan immediately before dissection. To test this step, we annotated a scan of a Hoechst-stained FFPE spleen section in AnnViewer and remounted the slide. For each of 20 square contours, Anubi registered a live camera frame against its reference render and applied the measured translation (Figure S1). Before registration, the median displacement between the live frame and the annotation was 37.4 µm. After registration, all 20 measured contours lay within the 5 µm laser-spot radius of their annotated positions. The largest remaining displacement was 3.69 µm (Figure 2C).

### Hydrodynamic flow collection after microdissection

The Eluflow flow cell adheres to the membrane and encloses the tissue section, which shields it from airflow and humidity changes during collection. The membrane forms the ceiling of the liquid-filled chamber, with the tissue section on its underside immersed in the liquid. The laser dissects the membrane from above (Figure 1C). A dissected contour is therefore released directly into the liquid. During dissection and collection the chamber is filled with 100% ethanol. Compared with water, ethanol has a lower surface tension and evaporates faster when the samples are dried for mass spectrometry. Tubing connects the chamber inlet and outlet to two syringe pumps (Figures 1A and 1B). The inlet pump draws ethanol from a reservoir. A collection line from the outlet pump is mounted on a liquid-handling robot, which moves it over the assigned well of a multiwell plate or over waste depending on the protocol step. During each dissection, the inlet pump starts dispensing ethanol into the chamber as the outlet pump starts drawing liquid out. This flow carries the released contour out of the chamber. The outlet pump then dispenses the contour through the collection line into the well. The two pumps run synchronized to keep the chamber pressure balanced so the membrane does not move vertically out of the laser focus.

### Flow in the sampled chamber depth follows the outlet axis

We characterized the flow pattern in the flow-cell chamber to investigate how excised material is carried to the outlet. We tracked particles at six chamber positions and three focal planes (Figures 3A–3C). The six positions were right after the upper and lower inlets, the upper and lower wings, where the chamber sides converge, the chamber center, and the outlet, spanning the chamber from inlet to outlet. Particles were tracked in water at an inlet flow of 159 µL min⁻¹. The three planes were 100, 200, and 300 µm above the bottom of the chamber. Pooled across all measured vectors, 93.2% had a positive outlet-directed component, and 78.6% in the weakest of the 18 position-by-plane groups. The mean directions of the 18 position-by-plane groups lay within 29° of the inlet-to-outlet axis.

**Figure 3.**
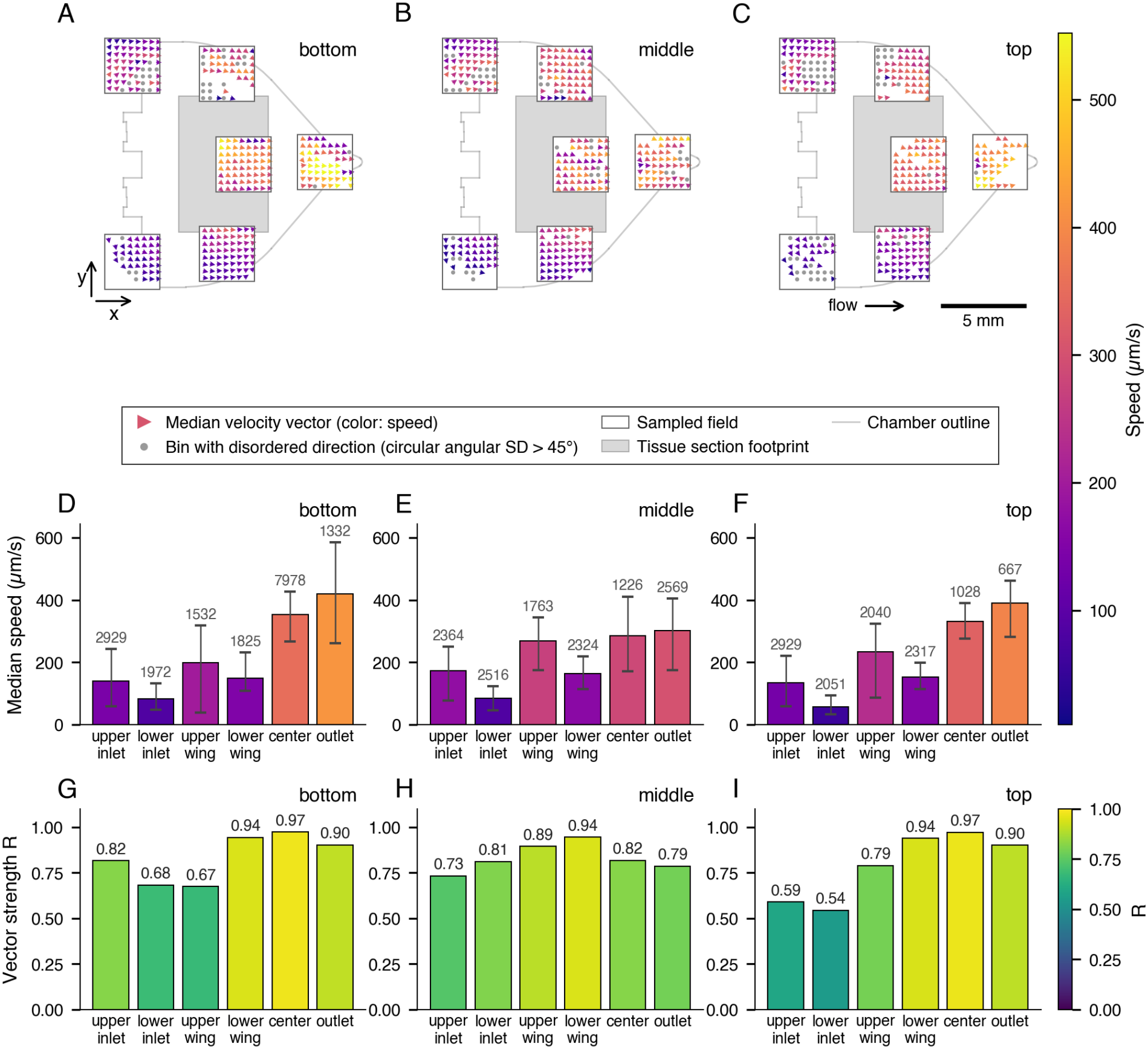
Flow in the sampled chamber depth is directed toward the outlet. Columns are focal planes 100, 200, and 300 µm above the bottom of the chamber (bottom, middle, top). **(A–C)** Median in-plane velocity vectors in 419 µm bins at six chamber positions, drawn on the chamber outline. Arrow length is fixed. Gray markers are bins with disordered direction (12.9% of bins with at least five vectors). Bins with fewer than five vectors are not drawn. Tissue section is mounted on the membrane ceiling above the sampled planes. **(D–F)** Median speed at the same positions. Whiskers show the interquartile range over velocity vectors. Bar color encodes speed on the scale of (A–C). Vector counts are above each bar. **(G–I)** Vector strength *R*, which approaches one when vectors share a direction. Bar color also encodes *R*. *n* = 41,362 velocity vectors from 1,685 trajectory segments in 18 acquisitions from one flow-cell session. See also Figures S2 and S3.

Median speed rose from the inlet positions toward the center and the outlet at every plane (Figures 3D–3F). The outlet had the highest median speed in each plane, 302–419 µm s⁻¹ across the three planes. The center came next, at 285–353 µm s⁻¹. Vector strength *R*, the length of the mean unit direction vector within a group, ranged from 0.54 to 0.97 across the 18 groups, highest at the center in the bottom and top planes and at the lower wing in the middle plane (Figures 3G– 3I). Directionality maps at each plane and multi-z trajectories gave the same spatial pattern (Figures S2A–S2C and S3). Within the sampled chamber depth, transport was therefore directed toward the outlet.

### Dissection and collection with and without the flow cell

To compare dissection and collection with and without the flow cell, we used a Leica LMD7, a laser capture microdissection instrument built for gravity-based collection (Figure 4A). Dissection and collection can fail independently, so we scored them as separate endpoints. We dissected 8,000 µm² squares of FFPE spleen sections mounted on a polyphenylene sulfide (PPS) membrane with and without the flow cell to score release and collection, and 500 µm² squares of bare PPS membrane to measure the laser impact zone. We define the laser impact line as the discolored band at the dissected edge. Impact-line squares were dissected with identical laser settings in both conditions. Squares for release and collection were dissected with different laser settings in each condition (STAR Methods). Release of a dissected contour was scored as a binary outcome (Figure 4B). The width of the laser impact line was a continuous quality measure of the dissection (Figure 4C). Collection was scored by imaging each well on a brightfield microscope and counting the wells that contained exactly one square (Figure 4D).

**Figure 4.**
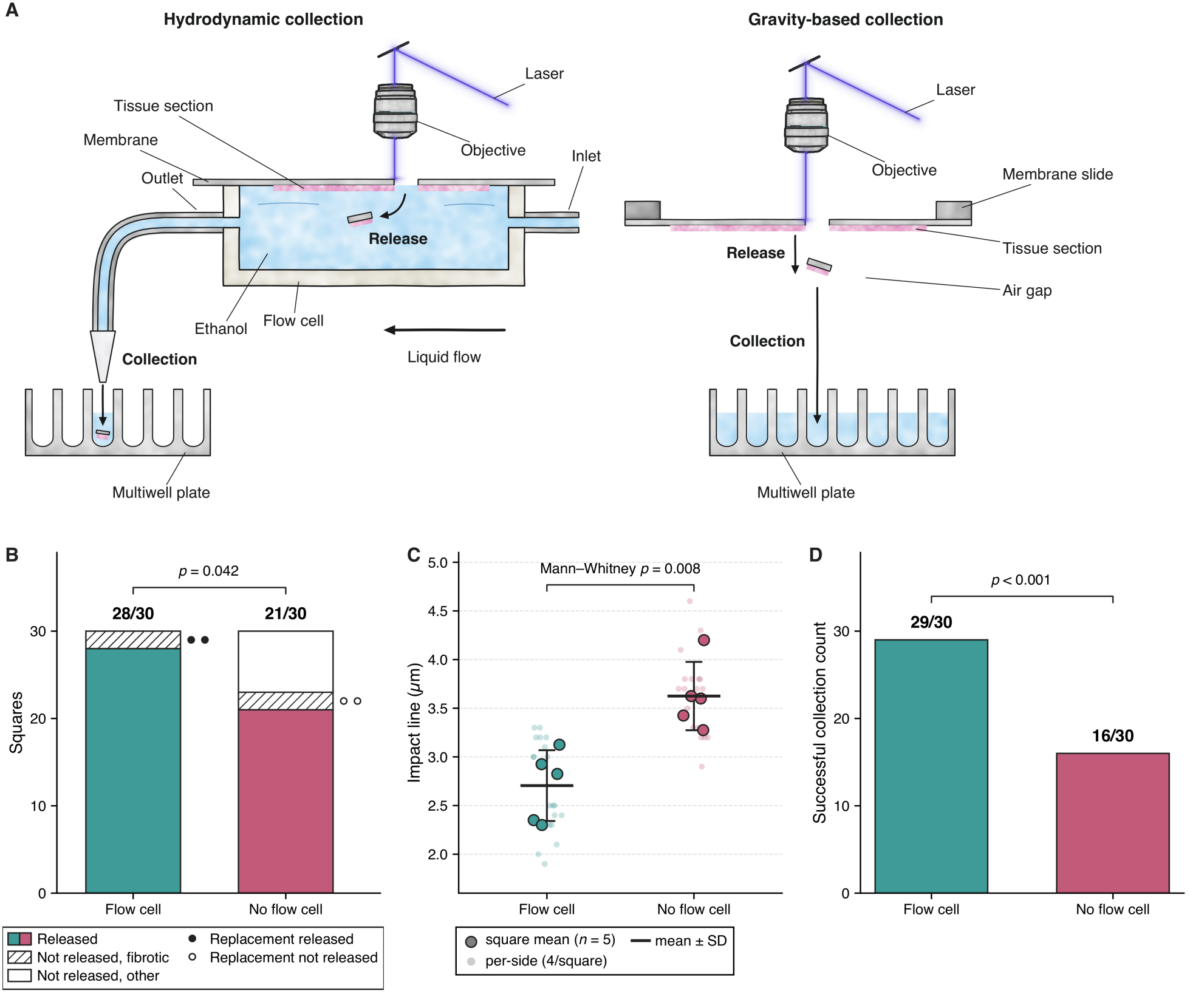
Release and collection of dissected FFPE contours and laser impact width on membrane, with and without the flow cell. **(A)** Hydrodynamic collection in the Eluflow flow cell and gravity-based collection without the flow cell. Schematic, not to scale. **(B)** Release of 8,000 µm² FFPE human spleen squares from their contour, dissected on a Leica LMD7 with or without the liquid-filled flow cell. Hatched segments are squares dissected over fibrotic tissue that were not released. Dots are the squares dissected at a new position in place of the fibrotic ones. *n* = 30 squares per condition, one run per condition. Two-sided Fisher’s exact test, *p* = 0.042. **(C)** Laser impact line width of 500 µm² squares of bare PPS membrane dissected on a Leica LMD7 with and without the flow cell. Lines and whiskers show mean ± SD for *n* = 5 independent squares per condition. Two-sided Mann–Whitney test, *p* = 0.008. **(D)** Collection of 8,000 µm² FFPE spleen squares dissected on a Leica LMD7, through the flow cell in flowing ethanol or by gravity into ethanol-prefilled wells without it. A well counts as collected when it contains exactly one square. *n* = 30 wells per condition, one run per condition. Two-sided Fisher’s exact test, *p* < 0.001.

With the flow cell, 28 of 30 squares were released (93.3%, 95% confidence interval [CI] 78.7–98.2). Without the flow cell, 21 of 30 squares were released (70.0%, 95% CI 52.1–83.3; difference 23.3 percentage points, 95% CI +3.5 to +41.8; two-sided Fisher’s exact test, *p* = 0.042; Figure 4B). The two replacement squares per condition, dissected to replace original squares that lay over fibrotic tissue, were not counted. Both were released with the flow cell and neither without it. In the run without the flow cell, we attributed the failed releases to electrostatic charge, which can retain dissected membrane pieces on the slide.^23^ Contours displaced by this charge were missed by the middle pulse the LMD7 fires to release a dissected contour. Higher release with liquid support is consistent with the liquid keeping the membrane flat until the dissection was complete.

We next measured the width of the laser impact line on five independent squares per condition, with and without the flow cell (Figure 4C). With liquid support, the impact line was approximately 25% narrower, 2.71 ± 0.36 µm (mean ± SD) against 3.63 ± 0.35 µm without support (two-sided Mann–Whitney test, *p* = 0.008).

Collection into the plate was then scored with and without the flow cell, using a separate flow-cell run on different squares from the release count. With the flow cell, liquid flowing through the chamber carried the released squares through the outlet into the wells of a 96-well plate. Without the flow cell, released squares fell by gravity across the air gap into wells. Collection succeeded in 29 of 30 wells with the flow cell (96.7%, 95% CI 83.3–99.4) and 16 of 30 without it (53.3%, 95% CI 36.1–69.8; difference 43.3 percentage points, 95% CI +22.2 to +60.7; two-sided Fisher’s exact test, *p* < 0.001; Figure 4D). Of the 14 failed wells without the flow cell, 10 were empty and 4 contained more than one square, which we attributed to delayed release of squares after electrostatic charge had accumulated.

### Proteomics of Eluflow isolates

To test whether the recovered material yields deep proteomic measurements, we dissected 8,000 µm² squares of white pulp from one FFPE spleen section on Eluflow and analyzed them by liquid chromatography–tandem mass spectrometry (LC–MS/MS). We measured three Eluflow isolates as technical replicates alongside three reference samples from gravity-based collection and three flow-through samples without dissection as a negative control (Figure 5A). To estimate the number of cells in a dissected square, we counted the nuclei segmented in Figure 2 within five white-pulp squares of 8,000 µm². After correcting for nuclei that appear in more than one section (Abercrombie correction), a white-pulp square contained about 40–50 cell equivalents (STAR Methods). A second readout was low-pass whole-genome sequencing of one larger white-pulp region of 20,000 µm², about 100–130 cell equivalents at the same density.

**Figure 5.**
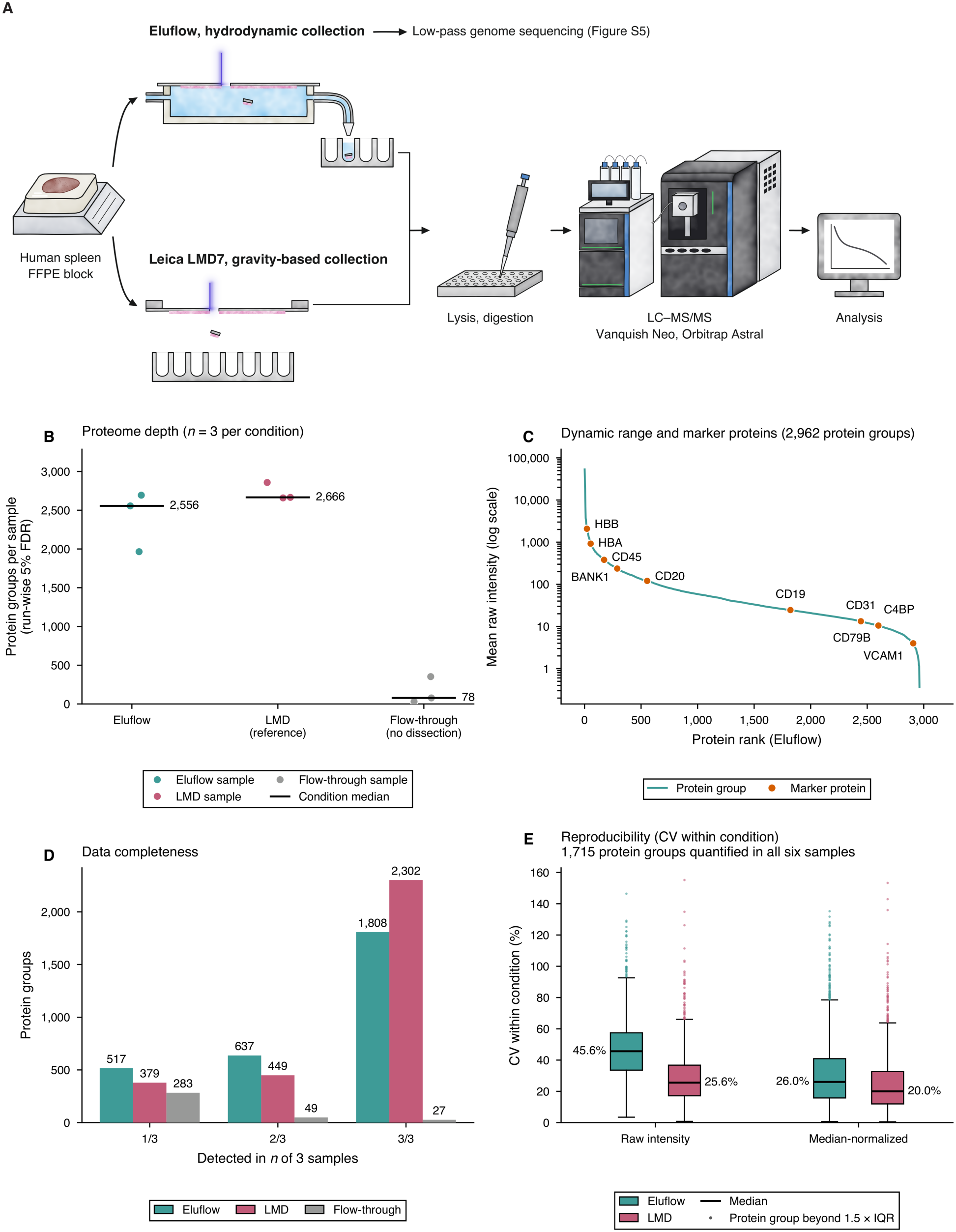
Eluflow isolates from FFPE human spleen regions of about 40–50 cell equivalents (8,000 µm², 4.0 µm sections) yield low-input proteomes. Precursors and protein groups are filtered at a 1% experiment-wide false discovery rate (FDR). Contaminants are removed (STAR Methods). **(A)** Workflow for squares collected by flow on Eluflow or by gravity on the Leica LMD7 (LMD reference), from dissection to LC–MS/MS. Schematic, not to scale. **(B)** Protein groups per sample, counting only groups that also passed a 5% run-wise protein-group FDR, for Eluflow isolates, LMD reference samples, and no-dissection flow-through samples. **(C)** Rank-abundance curve of all 2,962 Eluflow protein groups by mean raw intensity over the Eluflow samples in which each was identified. **(D)** Protein groups identified in one, two, or three samples per condition. **(E)** Coefficients of variation across the three technical replicates of each condition, on unnormalized and median-normalized intensities, for the 1,715 protein groups quantified in all six samples. Boxes show the median and interquartile range (IQR). Whiskers extend to the furthest value within 1.5 × IQR. *n* = 3 technical replicates per condition, each an independent isolate from a single section. See also Figures S4 and S5 and Tables S1 and S2.

We identified 1,965–2,694 protein groups in the three Eluflow samples (median 2,556; Figure 5B), 2,659–2,858 in the reference samples dissected on the Leica LMD7 (LMD reference; median 2,666), and 31–353 in the flow-through samples (median 78). The flow-through range did not overlap either dissected condition. Flow-through and dissected samples were searched separately, so we compare them only qualitatively.

Acquisition-level quality control for these runs is reported in Figure S4, including per-sample identifications and unnormalized intensity distributions (Figures S4A and S4B). The mean pairwise Pearson correlation of log2 intensities within each condition was 0.87 for hydrodynamic collection on Eluflow and 0.90 for gravity-based collection on the LMD7 (Figure S4C). MS2 spectrum counts had a coefficient of variation (CV) of 0.5% across the nine runs, so differences in identifications between conditions did not arise from uneven acquisition (Figure S4D).

The Eluflow and LMD reference samples reached similar median depth and differed in data completeness. Across the three Eluflow samples, 2,962 protein groups were identified in total, including B-cell proteins (CD19, CD20, CD79B, and BANK1), the leukocyte marker CD45, hemoglobin α and β, the vascular proteins CD31 and VCAM1, and the complement regulator C4BP (Figure 5C). The 1,808 protein groups quantified in all three Eluflow samples were 61% of that total, against 74% for the LMD reference (Figure 5D). The shallowest sample in either condition was an Eluflow sample with 1,965 protein groups.

To compare replicates, we computed CVs on the 1,715 protein groups quantified in all six samples. After median normalization, the median CV was 26.0% for Eluflow and 20.0% for the LMD reference (Figure 5E). Both values include variation from dissection, collection, preparation, and injection. On raw intensities, the median CVs were 45.6% and 25.6% (Figure 5E). The higher raw CV for Eluflow came partly from differences in overall signal, because the summed intensity of these protein groups had a CV of 33.7% over its three samples against 11.3% for the LMD reference. Summed intensity rose across the three Eluflow samples in injection order. The sample with the least signal, which also had the fewest protein groups, was the first of the six injected.

The same platform yielded DNA from that larger region, which was sequenced without whole-genome amplification. The fragment size of the lysate was measured on a Bioanalyzer electrophoresis chip (Figure S5A). The remaining lysate was submitted to the sequencing provider, which prepared a low-input whole-genome library (SureSelect XT Low Input, Agilent). Low-pass whole-genome sequencing produced 8.78 million read pairs. Adapter trimming left 17.4 million reads, of which 81% aligned to the human reference genome. Removing read pairs with an alignment clipped at both ends to fewer than 32 bases left 67% of the trimmed reads aligned. Duplicates made up 53% of the remaining reads. The non-duplicate reads had a median fragment length of 106 bp (Figure S5B) and covered chromosomes 1–22 at a mean of 0.10×, at which published low-pass studies obtain copy-number profiles.^31,32^ At this coverage, read counts in 1 Mb bins gave a genome-wide copy-number profile (Figure S5C). Its bin-to-bin noise, the median absolute pairwise difference (MAPD) between consecutive bins, was 0.06 in 1 Mb bins and 0.24 in 50 kb bins. Table S1 compares these metrics with published low-pass sequencing studies.

## Discussion

Deep visual proteomics workflows are often fragmented across software and instruments, expensive, and technically challenging.^12,13,14,16,27^ Here we combined tissue scanning, image analysis, polygon generation, dissection, and hydrodynamic collection of tissue regions from membrane-mounted formalin-fixed paraffin-embedded (FFPE) sections on one instrument. Isolates collected from regions selected on the instrument’s images were analyzed by high-sensitivity mass spectrometry-based proteomics and by low-pass genome sequencing.

Eluflow runs imaging, analysis, and dissection on one instrument and so avoids the transfer to a second microscope and the alignment between two coordinate systems. One commercial instrument applying adhesive-based collection comes closest to this integration. It combines whole-slide imaging and laser dissection on the same microscope.^21^ Contours collected on this instrument reach a standard microplate only after a transfer.^21,30^ Eluflow needs no such transfer, because the flow carries each contour directly into a 96-well plate placed on a liquid-handling robot. We plan to further expand to continuous automated sample preparation or to one-pot processing in a single tip.^20,33^

To provide an alternative to scattered computational tools, we built AnnViewer, a single program for image analysis and polygon generation. AnnViewer is the companion to the software that controls the instrument, with both programs running in one environment. Frameworks such as OpenDVP run these steps across three open-source tools.^34^ AnnViewer runs all steps in one program, letting the operator swiftly run an end-to-end workflow from image analysis to polygon generation. Further published steps, such as automated optimization of the shape, area, and spacing of regions of interest, could be added in the future.^35^ We further integrated a pre-dissection alignment algorithm for each contour after remounting, to avoid any manual alignment. We envision this algorithm becoming practical when Eluflow is deployed to scan a larger cohort first and dissect it later.

Electrostatic charge on the membrane can retain dissected contours on the slide during gravity-based collection, so they do not fall into the vessel below.^23^ Ionizers and humidifiers have been reported to reduce this effect.^23,36^ While both need additional calibration and setup, the flow cell eliminates the air gap entirely and improves release and collection. Additionally, liquid support narrowed the laser impact line by approximately 25%. This improvement would matter most for small targets such as single cells, where the impact line takes up a larger part of the dissected area.

Eluflow isolates of about 40–50 cell equivalents reached a median proteome depth similar to that of reference samples from gravity-based collection. Data completeness was lower and coefficients of variation were higher than in the reference samples, with completeness limited by one Eluflow sample of lower total signal. These differences may stem from the setup and manufacturing of the prototype. Eluflow currently combines a 405 nm continuous-wave diode laser head with an open-source widefield fluorescence microscope. The modular build will allow us to integrate a pulsed ultraviolet laser to reduce laser impact, and a piezo stage to increase dissection precision.

Low-pass genome sequencing of one larger Eluflow isolate of about 100–130 cell equivalents gave reads consistent with FFPE-derived human DNA. This isolate contained less than 1 ng of DNA by its cell count, below the 5 ng used in a published ultra-low-input protocol for low-pass sequencing of FFPE DNA.^37^ With further optimization of low-input library preparation, liquid-flow laser capture microdissection should also support genomic readouts from image-defined regions.

Beyond the proposed hardware changes, we plan to extend the assay development on the flow cell to indirect immunofluorescence staining to improve cell phenotyping. Further, Eluflow provides the foundation to extend this to multiplexed phenotyping with its already automated microfluidic infrastructure. The instrument could then run protocols that stain, image, and strip antibodies in repeated cycles, such as iterative indirect immunofluorescence imaging. ^38^ Staining, scanning, annotation, and dissection of each section would then take place on one microscope. With this workflow, we envision Eluflow as a basis for molecular profiling of image-defined regions of archival tissue across large cohorts.

## Resource availability

### Lead contact

Further information and requests for resources should be directed to and will be fulfilled by the lead contact, Emma Lundberg.

### Materials availability

This study did not generate new unique reagents. The printer, resin, and post-processing equipment used to fabricate the flow cell are named in STAR Methods and, with all other commercial materials, in the key resources table.

### Data and code availability

- Proteomics data have been deposited with ProteomeXchange through PRIDE under **PXD088405**, together with mzTab exports of the protein-group and precursor tables in Table S2.
- Processed DNA sequencing data (read counts at each processing step, the fragment length distribution, the coverage of chromosomes 1–22 and log2 ratios in 1 Mb bins) will be deposited at Zenodo with the figure source data and will be publicly available as of the date of publication. Raw sequencing reads are not publicly available, because the tissue vendor could not confirm that the donor consented to public release of genomic data. They are available on request to the lead contact under a data use agreement that prohibits any attempt to identify the donor.
- The tiles, stitched scan and camera frames analyzed in Figure 2, the particle-track velocity vectors of Figure 3 and the figure source data will be deposited at Zenodo under **10.5281/zenodo.24729974**. Other microscopy data reported in this paper will be shared by the lead contact upon request.
- Original analysis code, including the stitching, image analysis and pre-dissection registration behind Figure 2, will be deposited at GitHub (https://github.com/CellProfiling/eluflow_analysis) under the MIT license and archived at Zenodo under **10.5281/zenodo.24729974**, and will be publicly available as of the date of publication.
- The code recomputes the numbers reported in the text from the deposited data. It includes pinned software environments. Its proteomics part recomputes the Figure 5 and Figure S4 values from the Spectronaut exports in the PRIDE deposit.
- Any additional information required to reanalyze the data reported in this paper is available from the lead contact upon request.

## Limitations of the study

All dissections were performed on one Eluflow instrument and one Leica LMD7. All tissue came from one human spleen block and was mounted on polyphenylene sulfide membrane. Realignment was measured on one remounted slide. Flow direction was mapped with spherical tracers in water at 159 µL min⁻¹, as a proxy for the flat, square contours carried in ethanol at up to 1.3 mL min⁻¹ during dissection. The DNA readout comes from one library at 0.10× coverage.

This depth suffices for copy-number changes at whole-chromosome scale and is too low for focal or subclonal calls. The regions dissected on Eluflow covered 8,000 µm² for proteomics and 20,000 µm² for DNA sequencing. For single-cell and subcellular targets, a pulsed ultraviolet laser may be preferable to the continuous-wave diode laser of Eluflow, which has a 10 µm spot.

## Supporting information

Table S2. Proteomic identifications and quantities for Figure 5

## Acknowledgments

This work was supported by unrestricted funds available to E.L. We thank Mohammad Asif Zaman and the Hesselink group, Stanford University, for advice on laser selection for tissue dissection and for the loan of the power meter used to measure laser power. We thank Frederic Ballllosera Navarro for PIPΣX, whose image-analysis steps AnnViewer adapts. We thank Ana Martinez Casals for reviewing the Eluflow system design and for feedback during its development.

## Author contributions

N.D. and E.L. conceptualized the methodology and analysis. N.D. developed the methodology, designed and built the Eluflow platform and developed the Anubi control software and the AnnViewer analysis software, performed the investigation and the validation, and wrote the original draft. K.S. performed the mass-spectrometry investigation and reviewed and edited the manuscript. E.L.M. contributed to the release and collection experiments. E.L. supervised the project and acquired funding. All authors read and approved the final manuscript.

## STAR Methods

### Key resources table

| REAGENT or RESOURCE | SOURCE | IDENTIFIER |
|---|---|---|
| **Antibodies** |  |  |
| Anti-CD68 primary antibody, clone EPR20545 (rabbit monoclonal) | Abcam | Cat# ab213363, RRID: AB_2801637, Lot 1006840-67, 0.63 mg mL<sup>-1</sup> |
| Goat anti-rabbit IgG (H+L) highly cross-adsorbed, Alexa | Invitrogen | Cat# A-21245, RRID: AB_2535813, Lot 2497486, 2 |
| REAGENT or RESOURCE | SOURCE | IDENTIFIER |
| Fluor 647 |  | mg mL<sup>-1</sup> |
| **Biological samples** |  |  |
| Human spleen FFPE tissue (block used in this study) | OriGene Technologies (Tissue Biorepository, Rockville, MD) | Cat# CB802566 |
| **Chemicals, peptides, and recombinant proteins** |  |  |
| Hoechst 33342, trihydrochloride trihydrate (nuclear counterstain) | Invitrogen | Cat# H3570, Lot 3179517 |
| Triethylammonium bicarbonate, 1 M | Thermo Fisher Scientific | Cat# 90114 |
| n-Dodecyl-β-D-maltoside (DDM) | Sigma-Aldrich | Cat# D4641-1G |
| Trypsin/Lys-C Mix, mass-spectrometry grade (first digest) | Promega | Cat# V5072 |
| Sequencing Grade Modified Trypsin (second digest) | Promega | Cat# V5113 |
| Formic acid, 99.0%+, Optima | Fisher Scientific | Cat# A11710X1-AMP |
| REAGENT or RESOURCE | SOURCE | IDENTIFIER |
| LC/MS grade |  |  |
| Formic acid solution, 0.1% (v/v) in water, LC-MS hypergrade | Millipore Sigma | Cat# 1590134000 |
| Acetonitrile, Optima LC/MS grade | Fisher Scientific | Cat# A955-500 |
| Water, LC-MS grade | Millipore Sigma | Cat# 1153334000 |
| Citrate antigen-retrieval buffer, 10× pH 6.0 | Sigma-Aldrich | Cat# C9999-1000mL |
| Triton X-100 | Sigma-Aldrich | Cat# T8787 |
| Bovine serum albumin, lyophilized powder, ≥96% | Sigma-Aldrich | Cat# A2153-10G |
| Ethanol, absolute, EMPARTA ACS analytical reagent | Sigma-Aldrich | Cat# 1070172511 |
| Ethanol, HPLC grade, ≥99.5% (well prefill, collection without the flow cell) | Sigma-Aldrich | Cat# 459828 |
| 2-Propanol (isopropanol) | Merck | Cat# 278475 |
| REAGENT or RESOURCE | SOURCE | IDENTIFIER |
| HistoChoice clearing agent | Sigma-Aldrich | Cat# H2779 |
| Tween-20 | Sigma-Aldrich | Cat# P1379 |
| TBS tablets | Medicago | Cat# 09-7500-100 |
| PBS tablets | Medicago | Cat# 09-9400-100 |
| **Critical commercial assays** |  |  |
| Bioanalyzer High Sensitivity DNA chip | Agilent | Cat# 5067-4626 |
| PicoPure DNA Extraction Kit | Thermo Fisher Scientific | Cat# KIT0103 |
| **Deposited data** |  |  |
| Mass spectrometry proteomics | This paper | PRIDE: PXD088405 |
| DNA-seq | This paper (Novogene service) | Zenodo: 10.5281/zenodo.24729974 (processed data); raw reads on request to the lead contact |
| Imaging and figure source data | This paper | Zenodo: 10.5281/zenodo.24729974 |
| Analysis code for this paper | This paper | GitHub: https://github.com/CellProfiling/eluflow_analysis, Zenodo: |
| REAGENT or RESOURCE | SOURCE | IDENTIFIER |
|  |  | 10.5281/zenodo.24729974 |
| cRAP contaminant protein sequences (116 entries) | The Global Proteome Machine Organization | https://www.thegpm.org/crap/; file downloaded April 2026 |
| Universal protein contaminant library | Frankenfield *et al.*, 2022 | https://github.com/HaoGroup-ProtContLib/Protein-Contaminant-Libraries-for-DDA-and-DIA-Proteomics |
| Human Protein Atlas, version 26 (RNA tissue-specificity classes) | Uhlén *et al.*, 2015 | https://www.proteinatlas.org |
| UniProt human reference proteome, reviewed entries with isoforms (42,547 entries) | UniProt Consortium | UP000005640, release 2026-04-15 |
| Human reference genome hg19 (read alignment) | UCSC Genome Browser | https://hgdownload.soe.ucsc.edu/goldenPath/hg19/bigZips/hg19.fa.gz |
| REAGENT or RESOURCE | SOURCE | IDENTIFIER |
| **Software and algorithms** |  |  |
| Spectronaut | Biognosys, Bruderer *et al.*, 2015 | v21.0 (build 21.0.260602.94842) |
| Squid+ control software (extended by Anubi) | Cephla; Li *et al.*, 2020 | https://github.com/Cephla-Lab/Squid |
| AnnViewer image-analysis modules | This paper | Steps used in this paper, deposited as standalone code with the analysis code for this paper |
| PIPΣX analysis scaffold | Mardamshina *et al.*, 2026 (ref. 27) | *Nat. Commun.*; https://doi.org/10.1038/s41467-026-77890-6 |
| Live dissection registration (component of Anubi) | This paper | Steps used in this paper, deposited with the analysis code for this paper |
| Stitching and pixel-size calibration (component of Anubi) | This paper | Steps used in this paper, deposited with the analysis code for this paper |
| OpenCV (SIFT feature registration) | opencv-python-headless 4.11.0.86 | https://opencv.org |
| OpenCV (video frame | opencv-python-headless | https://opencv.org |
| REAGENT or RESOURCE | SOURCE | IDENTIFIER |
| reading for particle tracking) | 4.12.0.88 |  |
| Cellpose-SAM nuclear segmentation (Cellpose v4.0.6) | Stringer *et al.*, 2021 (ref. 39); Pachitariu *et al.*, 2025 (ref. 40) | https://github.com/MouseLand/cellpose |
| Python | Python Software Foundation | v3.9.13, v3.10.15, and v3.11.14 |
| scikit-image (best-focus selection, illumination correction, cell masks, polygon contours) | scikit-image 0.25.2 | https://scikit-image.org |
| trackpy (particle tracking) | trackpy 0.6.4 | https://soft-matter.github.io/trackpy |
| SciPy | SciPy 1.13.1 and 1.15.3 | https://scipy.org |
| NumPy | NumPy 1.26.4 and 2.4.2 | https://numpy.org |
| pandas | pandas 2.1.3 and 2.3.3 | https://pandas.pydata.org |
| matplotlib | matplotlib 3.7.2 and 3.10.8 | https://matplotlib.org |
| openpyxl (Figure 4 analyses) | openpyxl 3.0.10 | https://openpyxl.readthedocs.io |
| REAGENT or RESOURCE | SOURCE | IDENTIFIER |
| cutadapt (adapter and quality trimming) | cutadapt 5.2 | https://cutadapt.readthedocs.io |
| BWA-MEM (read alignment) | BWA 0.7.19 | https://github.com/lh3/bwa |
| Picard (alignment filter, duplicate marking, coverage, fragment length) | Picard 3.5.0 | https://broadinstitute.github.io/picard |
| samtools (read filtering) | samtools 1.24 | https://www.htslib.org |
| QDNAseq (copy-number bins) | QDNAseq 1.30.0 with QDNAseq.hg19 1.24.0 | https://bioconductor.org/packages/QDNAseq |
| R | R Foundation for Statistical Computing | v4.1.1 |
| Agilent 2100 Expert (Bioanalyzer analysis) | Agilent | B.02.11.SI824 |
| Orbitrap Astral instrument software | Thermo Fisher Scientific | v2.1.132.17 |
| LAS X microscope software (collection-well imaging) | Leica Microsystems | v3.9.1.28433 |
| Leica LMD software (LMD7 laser microdissection) | Leica Microsystems | v8.3.745 |
| REAGENT or RESOURCE | SOURCE | IDENTIFIER |
| **Other** |  |  |
| Eluflow platform (instrument) | This paper | N/A |
| Eluflow microfluidic flow cell | This paper | WO 2026/015754 |
| PLH3D-XT-10 laser head (405 nm diode, Eluflow instrument) | OPT Lasers | Cat# 5902693111917 |
| Laser pulse-width-modulation controller | Yoctopuce | YPWMTX01 |
| Cavro XCalibur syringe pump, 4-port distribution valve (inlet) | Tecan | Cat# 30040994 |
| Cavro XCalibur syringe pump, 9-port distribution valve (outlet) | Tecan | Cat# 20740564 |
| 1 mL glass syringes for the Cavro XCalibur pumps | Tecan | Cat# 20725591 |
| Squid+ multimodal microscope (imaging and dissection platform of the | Cephla | https://cephla.com/product/squid/ |
| REAGENT or RESOURCE | SOURCE | IDENTIFIER |
| Eluflow instrument) |  |  |
| UPlanFL N 20×/0.50 objective, ∞/0.17/OFN26.5 (tissue scanning and dissection) | Olympus | Cat# UPLFLN20X |
| 4×/0.1 LWD Plan objective (particle tracking velocimetry) | BoliOptics | Cat# BM03033231 |
| Penta-band excitation filter (Eluflow imaging) | Semrock | FF01-391/477/549/639/741 |
| Penta-band dichroic mirror (Eluflow imaging) | Semrock | FF421/491/567/659/776-Di01 |
| Penta-band emission filter (405 nm channel) | Semrock | FF01-441/511/593/684/817 |
| Emission filter (640 nm channel) | Semrock | FF01-680/42 |
| Toupcam camera with Sony IMX571 sensor (Eluflow imaging) | ToupTek | N/A |
| REAGENT or RESOURCE | SOURCE | IDENTIFIER |
| Microm HM 355S rotary microtome (FFPE sectioning) | Thermo Scientific | N/A |
| MX35 Ultra disposable microtome blades, 34° edge, 80 mm | Epredia | Cat# 3053835 |
| Leica LMD7 laser microdissection microscope (dissection-quality and collection benchmark instrument) | Leica Microsystems | System No. 11888875 |
| HC PL FLUOTAR L 63×/0.70 CORR XT dry objective (impact-line measurement) | Leica Microsystems | Cat# 11506222 |
| HC PL FLUOTAR L 20×/0.40 CORR dry objective (release and collection dissections) | Leica Microsystems | Cat# 11506242 |
| Leica DMI8 inverted microscope (collection-well | Leica Microsystems | N/A |
| REAGENT or RESOURCE | SOURCE | IDENTIFIER |
| imaging) |  |  |
| HC PL FLUOTAR 2.5×/0.07 dry objective (collection-well imaging) | Leica Microsystems | Cat# 11506523 |
| PhenoPlate-96, black, optically clear flat bottom (collection plate) | Revvity | Cat# 6055302 |
| twin.tec PCR Plate 96 LoBind, semi-skirted, 250 µL (proteomics collection plate) | Eppendorf | Cat# 0030129504 |
| Parafilm M wrapping film | Fisher Scientific | Cat# S37440 |
| T100 Thermal Cycler | Bio-Rad | Cat# 1861096 |
| Agilent 2100 Bioanalyzer (DNA fragment-size measurement) | Agilent | Cat# G2939BA |
| Aluminum seals (evaporation control during lysis heating) | Thermo Fisher Scientific | Cat# AB0626 |
| Opentrons Flex liquid-handling robot (collection plate deck) | Opentrons Labworks | https://opentrons.com/products/flex |
| REAGENT or RESOURCE | SOURCE | IDENTIFIER |
| Acid-Resistant CentriVap Centrifugal Vacuum Concentrator | Labconco | Cat# 7810016 |
| Vanquish Neo nano-capillary UHPLC | Thermo Fisher Scientific | N/A |
| Orbitrap Astral mass spectrometer | Thermo Fisher Scientific | N/A |
| FAIMS Pro interface (integrated component of the Orbitrap Astral) | Thermo Fisher Scientific | N/A |
| Aurora Ultimate column (25 cm × 75 µm i.d., 1.7 µm C18) | IonOpticks | Cat# AUR4-25075C18 |
| Form 4 stereolithography printer (flow-cell fabrication) | Formlabs | N/A |
| High Temp Resin (flow-cell material) | Formlabs | Cat# FLHTAM02 (High Temp Resin V2) |
| Form Wash post-processing unit | Formlabs | N/A |
| Form Cure post-processing unit | Formlabs | N/A |
| REAGENT or RESOURCE | SOURCE | IDENTIFIER |
| PPS-membrane frame slides, 4.0 µm, enhanced adhesion | MicroDissect | Cat# MDG5P80WK |
| Fluorescent green polyethylene microspheres, 1.00 g cm<sup>-3</sup>, 38–45 µm (particle tracking) | Cospheric | Cat# UVPMS-BG-1.00 |
| SureSelect XT Low Input library preparation kit | Agilent | Cat# G9916A |
| NovaSeq X Plus sequencer (Novogene service) | Illumina | N/A |

### Experimental model and study participant details

#### Human-tissue procurement and ethics

Formalin-fixed paraffin-embedded (FFPE) human spleen tissue was purchased from OriGene Technologies in Rockville, Maryland. Every section used in this study came from block CB802566. The donor was a 51-year-old woman. Vendor pathology verification by hematoxylin-and-eosin review recorded normal spleen within normal limits at 100% normal cells, with an estimated 60% red pulp and 40% white pulp. The donor institution recorded no pathologic disease as the reason for surgery. The block had been banked by the vendor since at least January 2023. Pre-analytical handling is known only from the vendor’s description of its general tissue-banking practice and not from a block-specific record. According to that description, remnant surgical tissue was placed in 10% neutral-buffered formalin usually within 30–60 min of removal, fixed for a minimum of 6 h and a maximum of 18–24 h including the formalin steps of overnight processing, dehydrated through alcohols and xylene, and paraffin-embedded. Blocks were stored in a monitored environment at or below room temperature and were shipped refrigerated on cold packs. OriGene states that all samples are collected under Institutional Review Board (IRB)-approved protocols, that donors are explicitly asked for consent to future research use including uses unknown at the time of collection, and that de-identified coded case numbers protect donor privacy in accordance with the Health Insurance Portability and Accountability Act. The investigators received only de-identified coded material and had no interaction with donors. The work therefore did not meet the definition of research involving human subjects.

All work complied with the Declaration of Helsinki.

### Method details

#### Microfluidic flow cell

The flow cell features a collection chamber connected to distributed branched inlets and one recovery outlet. The chamber bottom is a glass coverslip bonded to the underside of the flow cell. The ceiling is the membrane, which the laser reaches from the dry side. A double-sided adhesive attaches the flow cell to the membrane slide. The body was printed by stereolithography on a Formlabs Form 4 in Formlabs High Temp Resin with the manufacturer’s default parameters, washed in isopropanol in a Formlabs Form Wash, and post-cured in a Formlabs Form Cure following the manufacturer’s procedure for that resin. The chamber was filled with phosphate-buffered saline (PBS) for imaging and with 100% ethanol for collection.

#### Optical and laser configuration

The Eluflow instrument was built on an inverted Cephla Squid+ widefield fluorescence microscope. Anubi adds laser, fluidic, lead screw, and liquid-handling control to the open-source Squid+ control software, which Cephla distributes under a BSD 3-Clause license.^41^ A PLH3D-XT-10 laser head (OPT Lasers, cat. 5902693111917) was mounted on a lead screw fixed to the microscope body. The laser head has a 405 nm continuous-wave diode with a 10 µm laser spot size whose output power was set by pulse-width modulation. The lead screw moves the head along *z*, so the laser focus is adjusted separately from the imaging focus. Scanning and dissection used the microscope’s integrated motorized *xy* stage (Cephla; rated 1 µm unidirectional repeatability) and its reference frame. Tissue was scanned in a snake pattern through an Olympus UPlanFL N 20×/0.50 objective (cat. UPLFLN20X; infinity-corrected, 0.17 mm coverslip correction, field number 26.5) onto a Toupcam camera with a Sony IMX571 sensor at 7.52 µm effective pitch. The scan covered the stained section as a 7 × 12 mosaic of 2,084 × 2,084 px tiles at 0.7056 mm pitch, overlapping by 84 µm. Two channels, both excited by lines of the instrument’s laser engine, were recorded sequentially at each *z* plane, the 405 nm channel for the Hoechst counterstain (82 ms exposure, analog gain 20.0, 37.0% illumination intensity) and the 640 nm channel for Alexa Fluor 647 anti-CD68 (65 ms, analog gain 20.0, 33.0%). Both channels shared one excitation filter (FF01-391/477/549/639/741) and one dichroic mirror (FF421/491/567/659/776-Di01), both from Semrock. The 405 nm channel was recorded through a Semrock FF01-441/511/593/684/817 emission filter. The 640 nm channel was recorded through a Semrock FF01-680/42 emission filter.

#### Best-focus selection

At each tile position the scan was acquired as a *z*-stack at 2.5 µm spacing. The in-focus plane was selected after acquisition, independently for each tile and each channel, so the two channels of one tile could use different planes. Each plane was converted to grayscale, contrast-normalized by contrast-limited adaptive histogram equalization (clip limit 0.02), and scored by the variance of its Scharr gradient magnitude, both computed with scikit-image 0.25.2. The highest-scoring plane was passed to stitching as a single-plane image.

#### Stitching and pixel-size calibration

Tiles were first placed on a regular grid with the nominal 220-pixel overlap. Their positions were then measured by phase-correlation registration of adjacent tiles on the 405 nm channel. The resulting positions were applied to all channels. A global adjustment solved every tile position from these measurements. A weighted least-squares fit of the pixel-to-stage map gave the sample-plane pixel size, 0.379 µm per pixel for the scan of the stained section. This pixel size is referenced to the stage’s own reported displacement. A per-channel flat field, estimated from a sample of tiles, was applied to each tile when it was placed in the stitched scan. Each pixel in an overlap came from a previous tile in the grid order, without blending. Methods S1 gives the acceptance gates, distortion correction, and solver settings.

#### Fluidic control and collection

Paired Tecan Cavro XCalibur syringe pumps fitted with 1 mL glass syringes drove flow through the flow-cell inlet and outlet. The outlet pump’s collection line was fixed inside a pipette tip on an Opentrons Flex, which positioned it above the addressed well of the collection plate on its deck. The inlet pump’s rotary valve connected its syringe to a 100% ethanol reservoir or to the flow-cell inlet. The outlet pump’s valve connected its syringe to the flow-cell outlet or to the collection line. The two pumps started during each dissection and ran synchronized. The inlet pump dispensed ethanol into the chamber while the outlet pump withdrew a nearly equal volume. After the dissection, the outlet pump aspirated the contour with the surrounding ethanol into its syringe and dispensed it into the collection line. Once the Opentrons Flex had positioned the pipette tip over the addressed well, the outlet pump flushed the contour into the well with additional ethanol. During each dissection, the pumps ran at a nominal maximum flow rate of 1.3 mL min⁻¹. All dissection, collection, and flow-tracking runs were performed at room temperature.

#### Particle tracking velocimetry

Fluorescent polyethylene particles (Cospheric UVPMS-BG-1.00, 38–45 µm, density 1.00 g cm⁻³) were driven through the flow-cell inlet at 159 µL min⁻¹ in water containing 0.03% Tween-20 to disperse them. Tracking used water because the particles clumped in ethanol, the dissection and collection medium. Seeding was sparse, at approximately 4–8 particles per frame across a 3.92 × 3.92 mm field of view. Videos were recorded at 4.5–15.8 frames s⁻¹, depending on the acquisition, on a Cephla Squid+ microscope with a BoliOptics 4×/0.1 LWD Plan objective (cat. BM03033231) at 1.88 µm per pixel, at planes 100, 200, and 300 µm above the chamber bottom, which bracket the chamber mid-depth and do not span its full range. Frames were read and converted to grayscale with OpenCV 4.12.0.88. Each video began with at least 17 s of frames recorded before flow started. The median of these frames was subtracted as background from every frame recorded under flow. At least the last 3 s of each video were not analyzed. Objects more than 30 gray levels above background and larger than 500 px, such as bubbles and debris, were set to zero, as was a 150 px margin at the frame edge. Each image was then rescaled so that its average intensity, smoothed by a running median over 51 frames, equaled the median for the whole video. Trackpy 0.6.4 linked particles between frames using the Crocker–Grier algorithm.^42,43^ Features were located with an expected diameter of 15 px, a minimum integrated brightness of 300, a separation of 30 px, and the trackpy default intensity percentile of 64. Linking used a search range of 50–77 px, depending on the frame rate of the video, with adaptive search (stop at 0.3 × the search range, step 0.9) and a memory of 3 frames. Trajectories shorter than 5 frames were discarded. Positions along each remaining trajectory were smoothed with a Savitzky–Golay filter (window 5, order 2) before velocities were computed between successive frames. Velocity vectors outside 5–1,000 µm s⁻¹ or within 150 px of the frame edge were removed. A first screen for stuck particles removed trajectories that spanned at least 10 frames with a median speed below 10 µm s⁻¹. Residual outliers were removed by a normalized median test adapted from the Westerweel–Scarano test, which compared each velocity component with the median of all other vectors within 150 µm in the same video (ε = 0.1 µm s⁻¹, threshold 3.0). A second screen then removed trajectories with a median speed below 30 µm s⁻¹ over at least 20 measurements. Trajectories left with fewer than 5 measurements were discarded last. Velocity vectors were binned at 419 µm and summarized by the median. The circular angular standard deviation is √(−2 ln *R*), where *R* is the length of the mean unit direction vector within a bin. Bins with a circular angular standard deviation above 45° were classed as disordered. Bins with fewer than five vectors were not drawn in the vector maps.

#### Sectioning and slide mounting

The tissue block was sectioned at 4.0 µm on a Microm HM 355S rotary microtome (Thermo Scientific) using disposable MX35 Ultra blades (Epredia, cat. 3053835, 34° edge, 80 mm). Sections were mounted on 4.0 µm polyphenylene sulfide (PPS) membrane frame slides (MicroDissect, enhanced adhesion, cat. MDG5P80WK).

#### Hoechst and CD68 immunofluorescence staining

Slides were held tissue-side up on a 55 °C heat plate for 25 min, cooled for 5 min, and deparaffinized in two 5 min changes of HistoChoice clearing agent. Sections were rehydrated through a graded ethanol series (100%, 100%, 90%, 70%, 50%, 30%, 5 min each) into two changes of Milli-Q water. Heat-induced epitope retrieval used 1× citrate buffer (pH 6.0) at 95 °C for 20 min, after which the container was cooled on ice until the buffer cleared. Slides were rinsed in Milli-Q water and then 1× PBS (5 min each), permeabilized in 0.3% Triton X-100 in PBS for 10–15 min, and blocked in 5% bovine serum albumin (BSA) in PBS for 30 min, both at room temperature.

CD68 was labeled overnight at 4 °C with Abcam ab213363 (clone EPR20545) at 1:200 (3.15 µg mL⁻¹) in 1% BSA and 0.1% Triton X-100 in PBS, applied as 200 µL per slide under a Parafilm cover. Slides were washed three times for 15 min in Tris-buffered saline with 0.1% Tween-20 (TBST). Bound primary antibody was detected with Invitrogen A-21245 goat anti-rabbit Alexa Fluor 647 at 1:500 (4 µg mL⁻¹) in the same diluent for 60 min at room temperature in the dark, followed by three 5 min TBST washes. Nuclei were counterstained with Hoechst 33342 (Invitrogen, cat. H3570) at 1:5,000 (2 µg mL⁻¹) for 20 min at room temperature. Slides were rinsed for 10 min in TBST and 5 min in 1× PBS.

The Eluflow flow cell was attached directly over the PBS-wet section. The chamber was primed with 1× PBS. The tissue scan was acquired through the PBS-filled flow cell. After imaging, the chamber was exchanged by pipette through 50%, 70%, and 90% ethanol (1–2 min per step, in the dark), primed with 100% ethanol through the inlet pump, and screw-sealed at the inlet and outlet ports for transfer. The section used to measure pre-dissection alignment was stained with Hoechst only. Sections dissected for proteomics and DNA sequencing were not stained. They went through the same heat-plate step, deparaffinization, and graded ethanol series into Milli-Q water and were dissected after rehydration.

#### AnnViewer annotation and coordinate transfer

Anubi acquired and stitched each scan. AnnViewer loaded the stitched scan for analysis and annotation. AnnViewer’s image-analysis workflow adapts the steps of PIPΣX.^27^ Added functions include crop-level parameter preview, region selection, histogram-based thresholding, and polygon editing. AnnViewer ran locally on the instrument laptop (NVIDIA RTX 3050 laptop GPU, 4 GB). Cellpose 4.0.6 provides nuclear segmentation with the Cellpose-SAM model.^39,40^ The stage position of a stitched pixel was computed from a stored map of every stitched pixel to its source tile and its position within that tile, the stage coordinates of that tile, and the pixel size calibrated at stitching.

#### Image analysis and polygon generation

The image analysis ran in AnnViewer on a rectangular region of the stitched scan at 0.379 µm per pixel. The region spans 4.080 × 3.462 mm. Both channels were flat-field corrected at stitching. Before segmentation, uneven brightness in the 405 nm channel was reduced in two steps. Squares of 790 µm (2,084 px) were first scaled to the mean intensity of the whole region. The image was then divided by a Gaussian estimate of its slowly varying illumination. Nuclei were segmented on this channel in overlapping tiles with a Cellpose-SAM model without rescaling, at a flow threshold of 0.3 and a cell-probability threshold of −0.021. The label images of the tiles were merged. Objects with an area outside 50– 2,000 px² were then removed (36 of 146,177). The remaining 146,141 nuclei had a median area of 35.9 µm². Each nucleus was expanded by 16 px (6.1 µm) into the surrounding background. CD68 intensity was measured on the 640 nm channel as stitched, averaged over the expanded cell excluding its nucleus, and reported as the cytoplasm mean. Cells were selected with a manually placed gate of 21.34–27.02 arbitrary units (a.u.) on this mean. This gate contained 16,237 of the 145,463 cells with a cytoplasm measurement (11.2%) and spanned the 22.6th to 33.7th percentile of their intensities. The outline of each selected cell was dilated by 5 px (1.9 µm), smoothed by six passes of Chaikin’s algorithm and simplified by the Douglas–Peucker algorithm at a tolerance of 0.5 px (0.19 µm). Outlines within 1 px (0.38 µm) of each other were then merged and interior holes were removed, giving 4,759 polygons with a median area of 280.9 µm² including the dilation margin (10th–90th percentile 131.0–1,077.6 µm²). The deposited analysis code and its parameter file contain all settings.

#### Feature-based alignment

Before each contour, Anubi registers a live camera frame to the stitched reference by scale-invariant feature transform (SIFT) matching with enhanced correlation coefficient (ECC) refinement in OpenCV 4.11.0.86.^44,45,46^ The Fast Library for Approximate Nearest Neighbors (FLANN) matches descriptors.^47^ Random sample consensus (RANSAC) constrains the homography.^48^ The transform is then refined by ECC maximization. SIFT keypoints describe the local gradient orientation around nuclei and tissue boundaries, which does not depend on absolute brightness. ECC maximization uses a criterion that is invariant to contrast and offset. Both tolerate the photometric difference between a live camera frame and a stored, contrast-stretched reference.

#### Pre-dissection alignment

For each contour, the stage moves to the annotation’s stored coordinates. Anubi then acquires a live camera frame, registers it against the reference, applies the resulting translation and acquires a second frame. A correction is applied when confidence is at least 0.3 and the Euclidean magnitude of the registered translation is at most 0.5 mm. Larger corrections are rejected and the stage moves to the uncorrected target. This threshold guards against a failed registration commanding a large stage move. The confidence score provides a coarse success gate and is not calibrated as a probability. The reference render and the live frame were bilateral-filtered before matching. ECC refinement used a 768 px window and accepted refinement shifts of up to 15 px at a correlation of at least 0.2. The coarse SIFT translation was kept when the refinement did not converge.

#### Alignment-residual measurement

We compared live camera frames with AnnViewer reference renders for 20 contours. Each render is a single-channel Hoechst crop of the stitched scan on which the annotation was drawn, centered on the annotation and saved with its stage center, so each residual is the remaining offset of the camera image against the annotation’s own coordinate frame. Anubi saved the before- and after-correction frames and entered each contour in the alignment log (Methods S1). The reported residuals were computed by re-registering each saved after-correction frame against its reference render, with a program separate from the one Anubi runs during alignment. The lower limit of this measurement was characterized over 50 trials by injecting known shifts of 2, 4, 6, 8, and 12 px in a random direction into 10 reference renders, degrading each with Gaussian blur (σ = 1.2 px) and additive Gaussian noise (standard deviation of 6 gray levels on a 0–255 scale) to model the render-to-camera difference, and registering them back.

#### Eluflow microdissection

Annotated contours were dissected by translating the *xy* stage beneath the fixed 405 nm beam. The laser ran at a duty cycle of 7.0%, which corresponds to 35 mW of the 500 mW rated output of the head. The stage followed each polygon edge twice, first at 0.04 mm s⁻¹ with an acceleration of 0.2 mm s⁻² after a 2.9 s stationary dwell at the contour start, then at 0.4 mm s⁻¹ and 0.8 mm s⁻² after a 0.15 s dwell.

Proteomics isolates were square regions dissected at a specified area of 8,000 µm². The DNA isolate was one square dissected at a specified area of 20,000 µm². Eluflow collection was automated. Collection of the reference samples dissected on the Leica LMD7 (LMD reference) was manually assisted. The LMD reference squares were dissected at 20× with power 23, aperture 6, speed 1, middle-pulse count 3, final pulse 5, pulse frequency 392, offset 122, and a head current of 95%. Squares that stayed attached after dissection were pushed off with additional laser pulses. For the three flow-through samples, the syringe pumps drove liquid through the flow cell into their wells with the laser off. The regions dissected for the molecular analysis were selected by eye on directly acquired region images rather than on a stitched tissue scan.

#### Nuclear density of the dissected area

Nuclear profiles per unit area were measured on the Hoechst channel of the CD68-stained serial section, with the Cellpose-SAM segmentation described above. We counted nuclear profiles by the centroid of each segmented cell in ten 8,000 µm² squares drawn on the same section, five in white-pulp follicles and five in red pulp. The squares contained 105–137 and 57–74 profiles. A 4.0 µm section transects nuclei. Every nucleus whose center lies within half a nuclear diameter of either face contributes a profile, so profile counts exceed the number of nuclei contained in the slab volume. Profiles were converted to cell equivalents, the number of nuclei and hence nucleated cells per slab volume, by the Abercrombie correction *N* = *P* × *t*/(*t* + *D*), with section thickness *t* = 4.0 µm and nuclear extent *D* = 6.76 µm, the equivalent-circle diameter of the median profile area of 35.9 µm².^49^ The factor *t*/(*t* + *D*) is 0.372 (0.33–0.40 for *D* between 8 and 6 µm). The white-pulp squares give 39–51 cell equivalents and the red-pulp squares 21–28. These counts are a serial-section proxy for the dissected isolates. The proteomics squares were dissected from white pulp of the unstained section and are reported at the white-pulp density. The DNA region was also dissected from white pulp and is reported at the white-pulp square density scaled to 20,000 µm², which gives 98 –127 cell equivalents. These are estimates from five squares of white pulp on one serial section.

#### Membrane dissection-quality assay

Bare PPS membrane, with no tissue mounted, was dissected on a Leica LMD7 (349 nm diode-pumped solid-state laser) with and without the liquid-filled flow cell installed, using the same HC PL FLUOTAR L 63×/0.70 CORR XT dry objective (Leica, cat. 11506222) and settings in both conditions (power 5, aperture 35, speed 1, specimen balance 0, 85% head current, 5,000 Hz pulse frequency, offset 150). Each condition contained 500 µm² squares from one matched run.

The width of the impact line was measured from the dissected edge to the start of the adjacent clear membrane with the on-screen distance tool of the Leica LMD7 software after digital zoom. Four side measurements were averaged per square. Before measurement, the dry-condition squares were rinsed in 70% isopropanol for 3 min to remove loose particulates. The same squares were then measured.

#### Release and collection counting

Squares of 8,000 µm² were dissected from FFPE spleen sections on the Leica LMD7 at 20× in three runs. Without the flow cell, the release and collection squares came from one run. With the flow cell, they came from two runs, one for release and one for collection, on a different day from the run without the flow cell and in different areas of the section. In each condition, two squares were dissected over fibrotic tissue and were replaced by squares dissected at a new position. The release counts include these two squares and exclude their replacements. The run without the flow cell used the LMD7 in its base configuration with an enclosure. It used the HC PL FLUOTAR L 20×/0.40 CORR dry objective (Leica, cat. 11506242) and published 20× settings (power 56, aperture 1, speed 15, middle-pulse count 1, final pulse −1, pulse frequency 801, offset 101) with a head current of 51%, above the published 37–45%.^50^ Both runs with the flow cell used a 20× objective with power 45, aperture 2, speed 15, middle-pulse count 2, final pulse −1, head current 90%, pulse frequency 630, and offset 120. All three dissection sequences ran automatically. A square counted as released when it had left its contour, judged from screenshots of the instrument’s live view taken right after the flow-cell run and from the video of the run without the flow cell. All squares were collected into Revvity PhenoPlate-96 plates (cat. 6055302), which have a cyclic-olefin bottom. Without the flow cell, each well was prefilled with 400 µL ethanol so that squares sank to the bottom, where they were counted, and did not stick to the well wall. With the flow cell, the wells received ethanol from the flow-cell outlet. Wells were imaged on a Leica DMI8 inverted microscope controlled by LAS X software with an HC PL FLUOTAR 2.5×/0.07 dry objective in transmitted brightfield, as a 2 × 2 tile scan per well, at 2.59 µm per pixel without the flow cell and at 5.17 µm per pixel with it, where the 12 focal planes were averaged and the average was flat-field corrected. Each well was scored manually as empty, one square, or more than one square. Only a well with exactly one square counted as collected.

#### DNA extraction and Bioanalyzer measurement

DNA was extracted from Eluflow-isolated material with the Arcturus PicoPure DNA Extraction Kit (Thermo Fisher Scientific, cat. KIT0103) by digestion in 10 µL Extraction Solution for 21 h in a heat block set to 65 °C, with a further 5 µL added after 7 h. Proteinase K was then inactivated at 95 °C for 10 min. To check fragment size, the lysate was measured on an Agilent 2100 Bioanalyzer High Sensitivity DNA chip (cat. 5067-4626) and then used directly for library preparation. The peak and concentration were taken from Agilent 2100 Expert. In FFPE DNA, fragment size and integrity measured by electrophoresis are associated with coverage uniformity, mean coverage, and sequencing success.^51,52^ The concentration readings were not used as a DNA amount, because they were near the assay’s lower limit (Figure S5A). The DNA amount was instead estimated from the number of cells in the dissected area.

#### Library preparation and sequencing

Novogene Corporation (Sacramento, California) prepared the library with the FFPE-compatible SureSelect XT Low Input kit (Agilent, cat. G9916A) and sequenced it on an Illumina NovaSeq X Plus with 2 × 151 bp paired-end reads, targeting 1 Gb of usable sequence, approximately 0.3× gross genome coverage. Even with complete recovery, the 98–127 cell equivalents estimated for the dissected area would contain less than 1 ng of DNA at 6.41–6.51 pg per diploid human genome.^53^ This is below the 10 ng minimum input in the kit’s protocol.^54^

Sequencing returned 8,778,827 read pairs. Adapter sequences and read ends with a quality score below 20 were trimmed with cutadapt 5.2. Read pairs containing a read shorter than 35 bp after trimming were discarded. The remaining reads were aligned with BWA-MEM 0.7.19 to the UCSC hg19 assembly with the Y pseudoautosomal regions masked. Read pairs were marked as unaligned with Picard 3.5.0 when the alignment of either read had fewer than 32 unclipped bases and was clipped at both ends. Duplicate reads were marked with Picard MarkDuplicates. Unaligned, secondary, supplementary and quality-failed reads were excluded with samtools 1.24. Mean coverage of chromosomes 1–22 was calculated with Picard CollectWgsMetrics over the non-gap bases of the reference, from non-duplicate reads at a mapping and base quality of at least 20, with overlapping bases of a read pair counted once. The median fragment length of the non-duplicate read pairs was calculated with Picard CollectInsertSizeMetrics. QDNAseq 1.30.0 with the QDNAseq.hg19 1.24.0 bin annotations (R 4.1.1) counted non-duplicate reads with a mapping quality of at least 37 in 1 Mb autosomal bins. It then removed bins flagged by its residual and blacklist filters, corrected the counts for guanine–cytosine (GC) content and mappability by locally estimated scatterplot smoothing (LOESS), normalized them to the median bin and smoothed outlier bins. The median absolute pairwise difference (MAPD) was the median absolute difference between the log2 ratios of consecutive retained bins in genome order, computed before outlier smoothing. The 50 kb profile was computed in the same way.

#### Sample preparation for mass spectrometry

Peptides were prepared manually using an adaptation of a low-input FFPE proteomics workflow.^12^ All samples were collected into one semi-skirted twin.tec 96 LoBind PCR plate with 250 µL wells (Eppendorf, cat. 0030129504). Isolated contours were centrifuged at 2,000 × *g* for 2 min, with Eluflow isolates still in the ethanol that carried them from the flow cell. The plate was then dried in a Labconco CentriVap vacuum concentrator at room temperature for 40 min. Each side of the well was washed with 7 µL of 100% acetonitrile, for 28 µL total. The plate was centrifuged at 2,000 × *g* for 10 min and dried again under the same conditions. Each well was then inspected visually.

Contours were suspended in 4 µL of 60 mM triethylammonium bicarbonate at pH 8.5 containing 0.013% n-dodecyl-β-D-maltoside. Samples were heated for 90 min at 95 °C in a Bio-Rad T100 thermal cycler with a 110 °C lid. Two stacked aluminum seals (Thermo Fisher Scientific, cat. AB0626) limited evaporation during heating and incubation. One microliter of 50% acetonitrile was added to reach 10% final acetonitrile. Samples were incubated for 60 min at 65 °C with an 80 °C lid and cooled to room temperature before the seals were opened. Disulfide reduction and cysteine alkylation were omitted to reduce handling of low-input samples. Proteins were digested at 37 °C for 4 h with 40 ng Trypsin/Lys-C mix and then overnight after adding 40 ng trypsin, each in 1 µL of lysis buffer. One microliter of 5% formic acid stopped digestion and brought the samples to about pH 2.5. Samples were then centrifuged at 10,000 × *g* for 2 min to pellet membrane residues. Six microliters of each sample were transferred to a 384-well plate for injection.

#### LC–MS/MS analysis

Four microliters of each sample were injected into a Vanquish Neo nano-capillary UHPLC coupled to an Orbitrap Astral mass spectrometer. Peptides were separated on an IonOpticks Aurora Ultimate C18 column (25 cm × 75 µm) held at 50 °C by an external column heater. Flow was 450 nL min⁻¹ for the first 2 min and 200 nL min⁻¹ from 2 to 19.5 min. Mobile phase B rose from 1% to 12% in the first 1.9 min, to 22.5% at 12 min, and to 40% at 19.5 min. A column wash at 99% mobile phase B and 300 nL min⁻¹ followed, reached at 22 min and held to the end of the 25 min method. After each run the Vanquish Neo equilibrated the column in its fast-equilibration mode under pressure control at 1,200 bar, with an equilibration factor of 3.0. Mobile phase A was 0.1% formic acid in water. Mobile phase B was 0.1% formic acid in 80% acetonitrile. Electrospray used a static 2 kV spray voltage with the ion transfer tube at 280 °C. The FAIMS Pro high-field asymmetric waveform ion mobility spectrometry (FAIMS) interface operated in standard-resolution mode at −48 V compensation voltage with 3.5 L min⁻¹ carrier gas. Precursor spectra were acquired in the Orbitrap at 240,000 resolution (at *m*/*z* 200) over 400–800 *m*/*z*, with a 100 ms maximum injection time and a normalized automatic gain control target of 500% (5 × 10⁶). Data-independent acquisition used 100 sequential 4 Th isolation windows without overlap, tiling the same 400–800 *m*/*z* precursor range. Fragment spectra were acquired in the Astral analyzer over 150–2,000 *m*/*z* with a normalized higher-energy collisional dissociation collision energy of 25%, an 8 ms maximum injection time and a normalized automatic gain control target of 800% (8 × 10⁴). Acquisition ran under Orbitrap Astral instrument software 2.1.132.17 (Thermo Fisher Scientific).

#### Raw mass-spectrometry analysis

Raw files were searched in Spectronaut 21.0, build 21.0.260602.94842.^55^ Spectronaut ran the library-free directDIA+ Deep workflow. The search database combined the reviewed (Swiss-Prot) entries of the UniProt human reference proteome with isoforms (UP000005640, release 2026-04-15, 42,547 entries) and a 116-entry contaminant database from the Common Repository of Adventitious Proteins (cRAP; file downloaded in April 2026). Trypsin/P specificity allowed two missed cleavages and peptide lengths of 7–52 residues. Precursor charge was unrestricted. Protein N-terminal acetylation and methionine oxidation were variable modifications. No fixed modification was used because cysteines were not alkylated. Precursors and protein groups were filtered at a 1% experiment-wide false discovery rate (FDR; Spectronaut precursor and protein *q*-value cutoffs of 0.01). Per-sample protein-group counts additionally required a run-wise protein-group FDR of 5% ( *q*-value cutoff 0.05). Protein groups identified by a single peptide were controlled with Spectronaut’s stratified single-hit protein FDR. Protein groups were quantified from MS2 peak areas using up to three peptides per protein group and up to three precursors per peptide. Cross-run normalization and imputation were disabled. Flow-through samples were searched in a separate Spectronaut analysis from the dissected samples, without shared FDR control, cross-run alignment, or normalization. Three blanks of collection ethanol taken from the bottle, which contacted neither tissue nor the flow cell, were searched in the same analysis. Table S2 lists the samples, the search settings of both analyses, and the protein-group and precursor quantities.

### Quantification and statistical analysis

Figure 2 image analysis, registration, and placement ran in Python 3.10.15 with NumPy 1.26.4 and SciPy 1.15.3. The Figure 3 and Figure 4 analyses ran in Python 3.9.13 with SciPy 1.13.1, NumPy 1.26.4, pandas 2.1.3, and Matplotlib 3.7.2. Figure 4 analyses also used openpyxl 3.0.10. Figure 5 analyses ran in Python 3.11.14 with NumPy 2.4.2, pandas 2.3.3, and Matplotlib 3.10.8. Before all proteomic analyses, we removed likely contaminants from the search output in two steps. In the first step, we removed every protein group matching an entry of a universal contaminant library.^56^ We also excluded non-human proteins, human trypsins and all keratins. In the second step, we removed protein groups that were detected in at least two of the three ethanol blanks and in which the Human Protein Atlas (version 26) classes every gene by RNA expression as tissue enriched, group enriched or tissue enhanced.^57^ We kept such a group when it is an immunoglobulin or when the atlas, for any of its genes, reports splenic immunohistochemistry staining, at least 5 normalized transcripts per million in spleen or bone marrow, or secretion to blood. Serum proteins and immunoglobulins, including albumin, transferrin and IgG heavy chains, stayed in the data. In total, we removed 171 of the protein groups identified in the six dissected samples. Log_2_ intensities were used where stated. Correlations were Pearson coefficients of log_2_ intensities over the protein groups quantified in both samples of a pair, calculated with pandas 2.3.3. Coefficients of variation were computed over the 1,715 protein groups quantified in all six samples, as the sample standard deviation across the three samples of a condition divided by their mean, on non-log intensities. For median normalization, each sample was divided by its median intensity over these 1,715 protein groups. Normalization to the median over all protein groups of a sample gave median coefficients of variation of 35.8% for Eluflow and 21.2% for the LMD reference. This median depends on the depth of a sample, since the protein groups outside the 1,715 had lower intensities.

The 18 position-by-plane groups contained 40 to 202 trajectory segments each, 1,685 in total. A trajectory segment is one trajectory that remained after filtering. The same particle can contribute more than one segment. We computed one direction per trajectory segment from the mean of its velocity vectors. The mean direction of a group is the circular mean over its segments, measured from the inlet-to-outlet axis (*x* in Figure 3A).

Figure legends identify the experimental unit and replicate type. Within each of Figures 4B and 4D, each condition is one run. The two conditions of each panel ran on different days. Two-sided Fisher’s exact tests (SciPy 1.13.1) compared the binary release and collection counts. Proportions carry Wilson score 95% confidence intervals. Between-condition differences carry Newcombe hybrid-score 95% confidence intervals. Figure 4C contains five independent squares per condition. The comparison used a two-sided Mann–Whitney test (SciPy 1.13.1, exact method) on the per-square means.

Figure 2C contains 20 contours from one section in one session. The residual is bimodal along *y*, so maximum displacement and the share of contours within the 5 µm laser-spot radius are the mode-independent summary. The lower limit of the registration measurement was 0.015 µm, the median distance between the measured and the injected shift vectors over *n* = 50 synthetic shifts.

The DNA result contains one library. Figure 5 contains three technical replicates per condition, each an independent isolate from a single section, with the two conditions dissected from different sections of the same donor block. All three Eluflow runs preceded all three LMD reference runs in one session. Exact *p*-values are reported for the Figure 4 comparisons, with values below 0.001 given as *p* < 0.001.

## Supplemental information

**Document S1.** Figures S1–S5, Table S1, and Methods S1.

**Table S2.** Proteomic identifications and quantities for the nine samples of Figure 5, related to Figure 5. (A) Sample list. (B) Protein groups, precursors, and peptides per sample after contaminant removal, with acquisition metadata. (C) Spectronaut search and acquisition settings of both analyses. (D and E) Protein-group quantities of the dissected samples and of the flow-through samples, which were searched separately, without normalization and after contaminant removal. (F and G) Precursor quantities of the same two analyses. FFPE, formalin-fixed paraffin-embedded; MS1, precursor-ion mass spectra; MS2, tandem mass spectra.

Declaration of generative AI and AI-assisted technologies in the manuscript preparation process

During the preparation of this work, the authors used Claude (Anthropic) to draft and edit manuscript text, to search the literature and check references, and to write code for instrument control, data analysis and figure plotting. After using this tool, the authors reviewed and edited the text and code as needed and take full responsibility for the content of the publication.

