## Supplementary material for "Liquid-flow laser capture microdissection enables deep proteomic analysis of archival tissue": Document S1. Figures S1-S5, Table S1, and Methods S1

Reference numbers refer to the reference list of the main article.

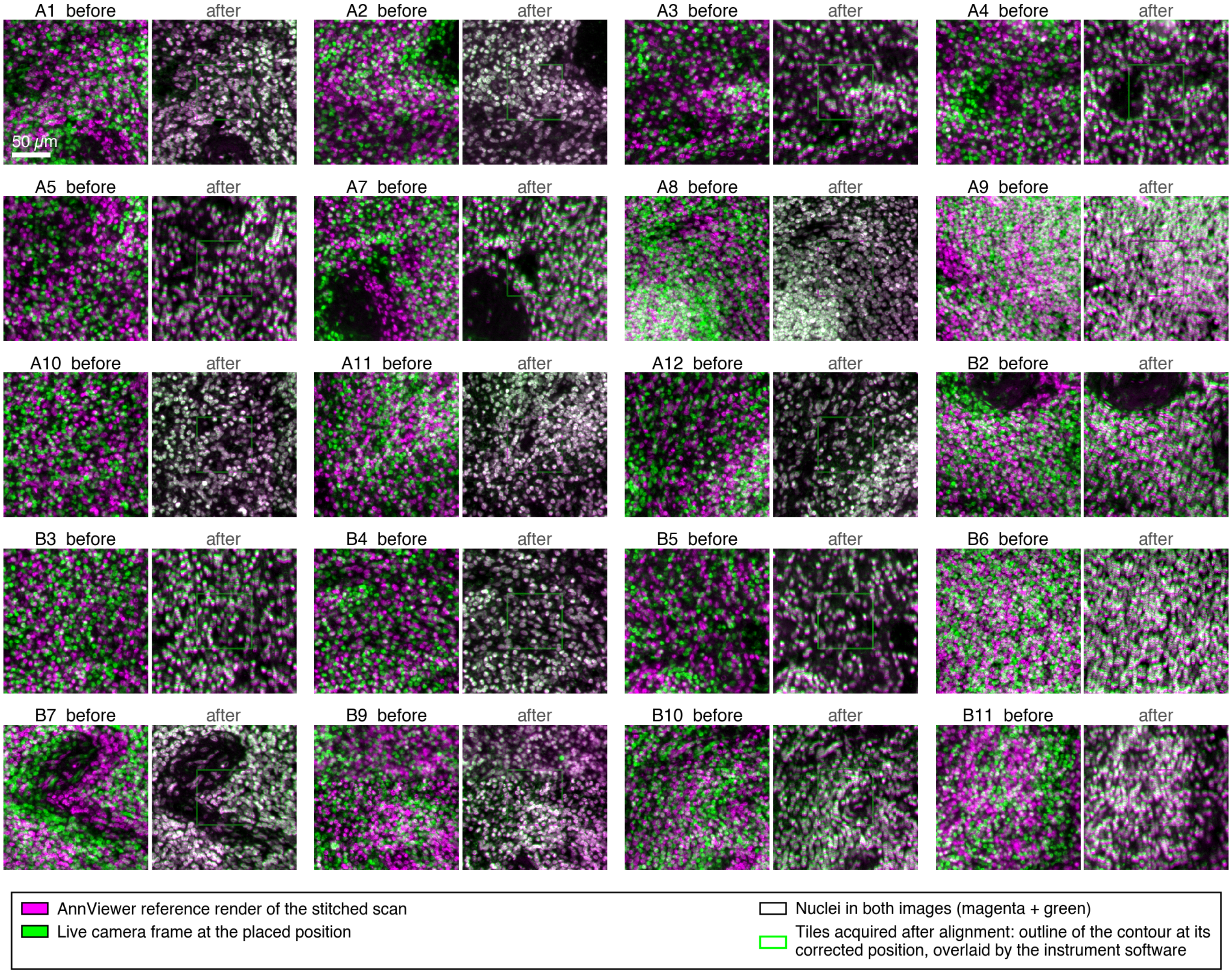


**Figure S1.** Nuclei-level correction of the annotation-to-stage alignment, related to Figure 2. Each pair of tiles shows one contour before and after pre-dissection alignment. Live camera frame (green) over reference render of the stitched scan (magenta). Nuclei that coincide appear white. Tiles A4 and B4, A8 and A9, and A11 and A12 show neighboring contours whose fields partly overlap. Scale bar, 50 $\mu$m. Faint rectangle present only in the tiles acquired after alignment is the outline of the contour at its corrected position, which the instrument software overlays on the image. Display range of each image, its own 1st to 99.5th intensity percentile. $n = 20$ contours, the same contours as in Figure 2C. Enhanced correlation coefficient of the refinement was 0.80–0.98 (median 0.95), above the 0.2 acceptance threshold (STAR Methods).

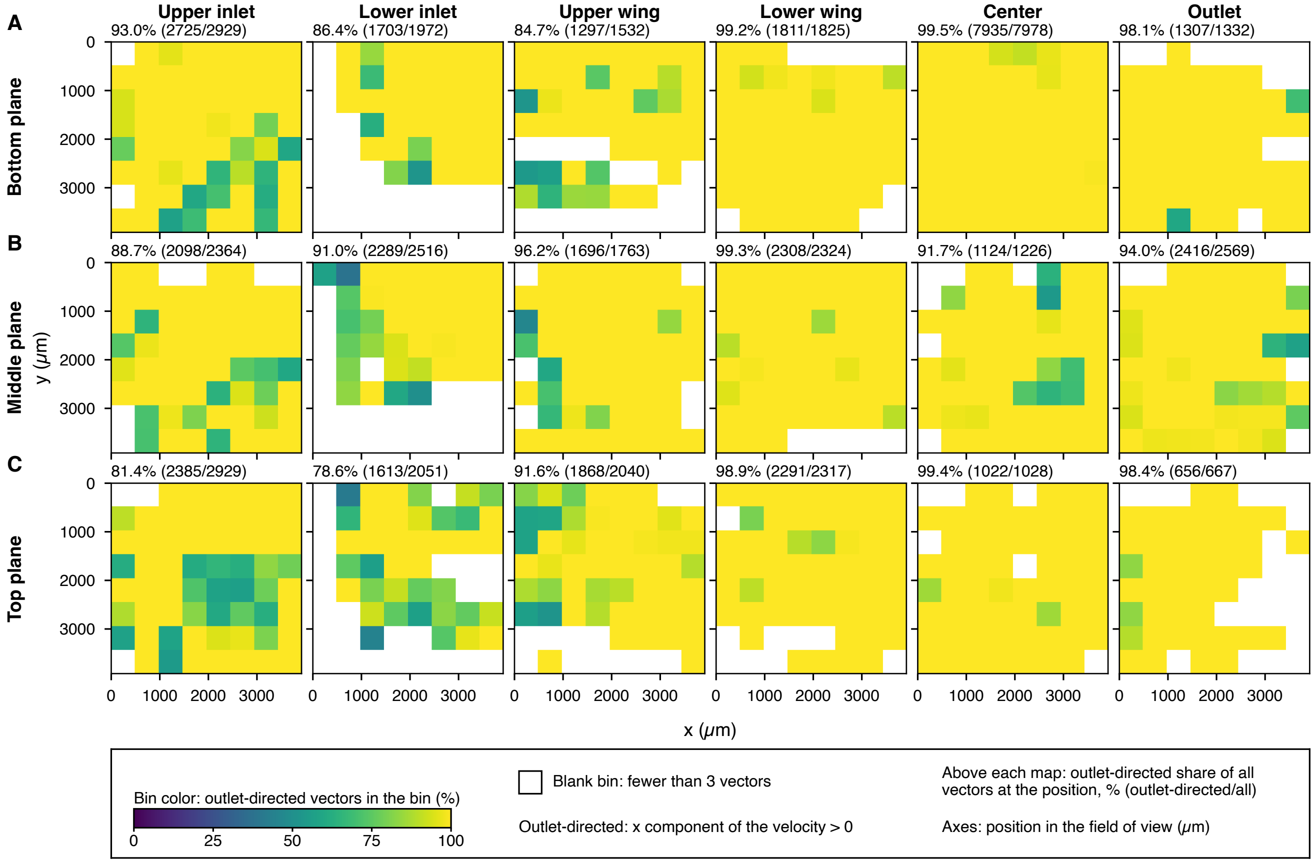


**Figure S2.** Outlet-directed fractions at the three sampled focal planes, related to Figure 3. **(A–C)** Bottom, middle, and top planes, 100, 200, and 300 $\mu$m above the chamber bottom, each at the six chamber positions of Figure 3. A grid of 8 × 8 square bins of 490 $\mu$m covers each 3,918 $\mu$m field of view. Bin color, percentage of velocity vectors with an outlet-directed $x$ component.

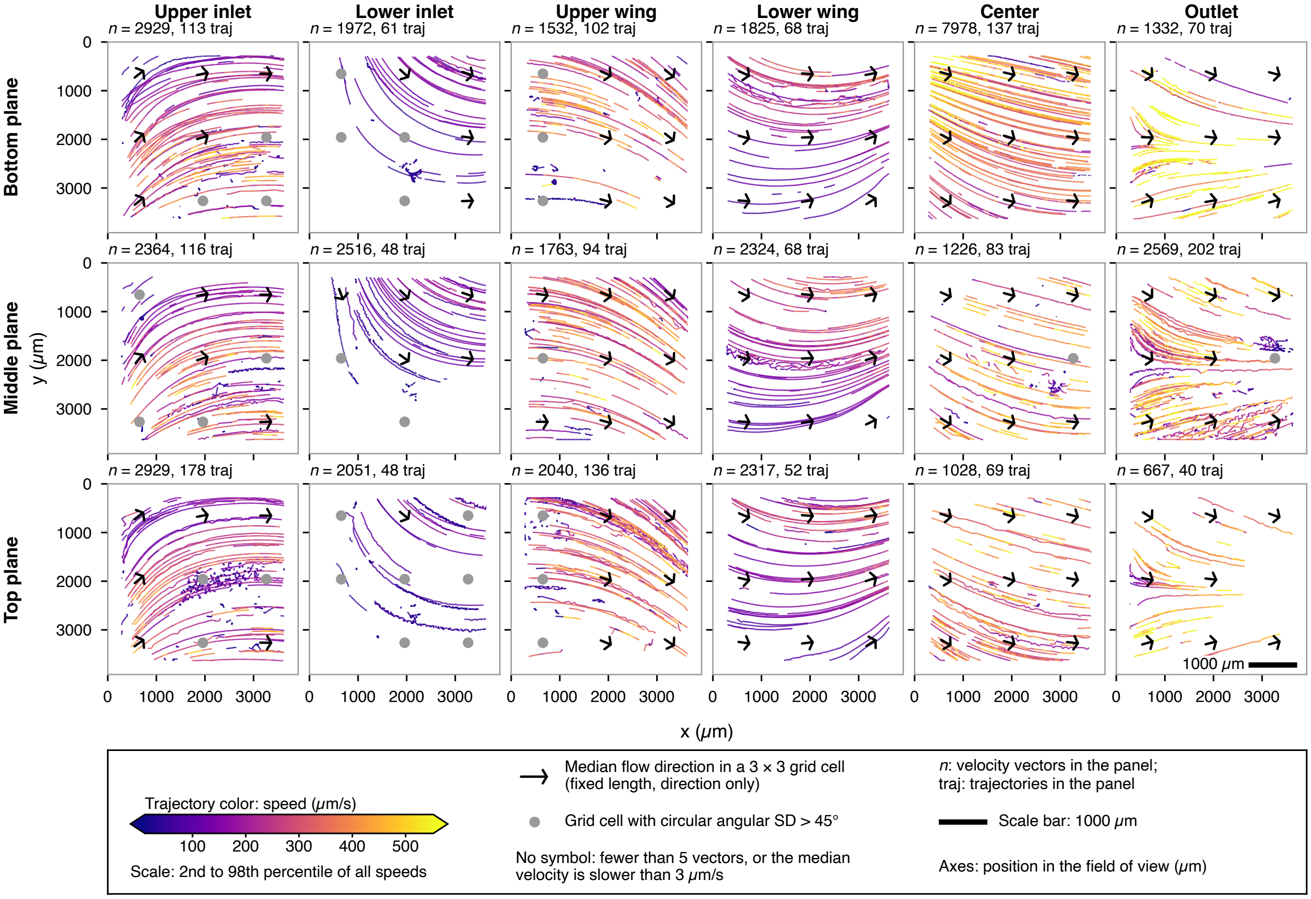


**Figure S3.** Particle trajectories across sampled planes and chamber positions, related to Figure 3. Rows are the bottom, middle, and top planes and columns the six chamber positions of Figure 3. Each panel shows particle trajectories colored by speed and median-flow arrows on a 3 × 3 grid.

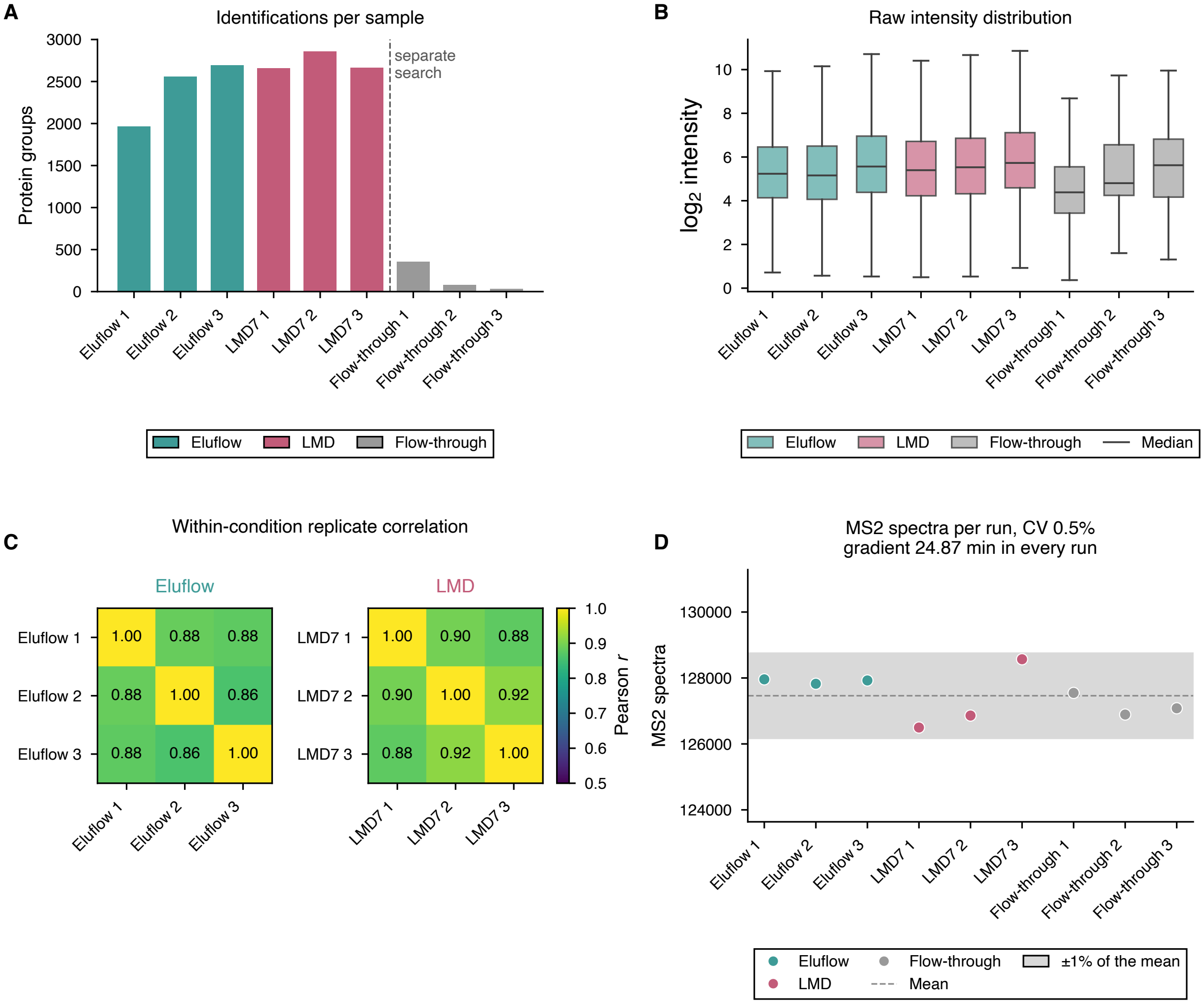


**Figure S4.** Quality control for the low-input proteomics acquisition, related to Figure 5. The panels show the nine samples of Figure 5, three each from Eluflow, the LMD reference dissected on the Leica LMD7, and no-dissection flow-through. **(A)** Protein groups identified per sample after removal of common contaminants, counted as in Figure 5B. **(B)** Distribution of raw log2 protein-group intensities per sample. Boxes show the median and interquartile range (IQR). Whiskers extend to the furthest value within 1.5 × IQR. Values beyond the whiskers are not drawn. **(C)** Pairwise Pearson correlation of log2 intensities within each condition, each computed on the 1,843–2,508 protein groups quantified in both samples of a pair. **(D)** MS2 spectra per run. CV, coefficient of variation; MS2, tandem mass spectrometry.

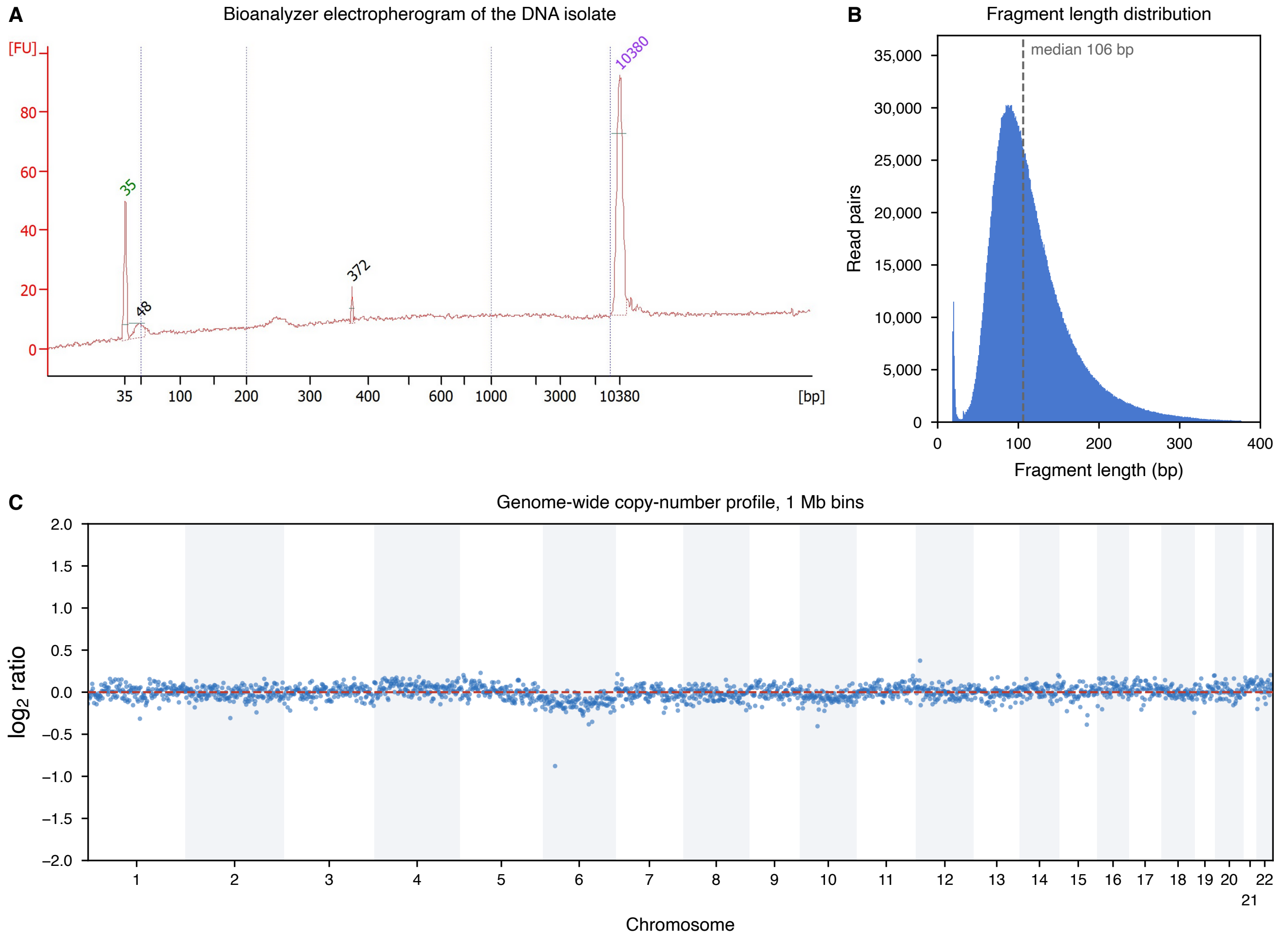


**Figure S5.** Quality of the DNA isolate and of its low-pass sequencing library from formalin-fixed paraffin-embedded (FFPE) spleen, related to Figure 5. **(A)** Bioanalyzer measurement of the DNA isolate, Agilent 2100 Expert output. Peaks at 35 bp and 10,380 bp are the kit’s lower and upper markers. The integrator called a peak at 372 bp with a concentration of 6.04 pg $\mu L^{-1}$, near the 5 pg $\mu L^{-1}$ lower limit of the assay’s quantitative range. One isolate was measured on one DNA chip. FU, fluorescence units. **(B)** Fragment length distribution determined from the non-duplicate aligned read pairs. Dashed line marks the 106 bp median. The peak near 20 bp contains pairs of 30 bp or less (1.3% of pairs), whose reads were at least 35 bp long and aligned over only about 20 bp. Pairs longer than 376 bp (0.7%) are not shown. **(C)** Genome-wide copy-number profile at 0.10× coverage. Each point is a 1 Mb autosomal bin. Dashed line marks zero. Shading alternates between chromosomes. Panels B and C derive from the single library prepared from this isolate.

**Table S1.** Low-pass sequencing metrics of the Eluflow DNA library and published values, related to Figure 5. Each row gives the value for this library, the published value, and the source.[31,32,37] The sequencing metrics come from the single library prepared from the DNA isolate in Figure S5A. The DNA input is estimated from nuclear counts (STAR Methods).

**Low-pass sequencing metrics of the Eluflow DNA library and published values**

| Metric | This library | Published value | Source |
| --- | --- | --- | --- |
| **DNA input** | less than 1 ng (estimated) | 5 ng, eight FFPE libraries | *ref. 37* |
| **Reads aligned to the human reference** | 81% | 97.7–99.4% in the same eight libraries | *ref. 37* |
| **Duplicate rate** | 53% | 4.2–12.7% in the same eight libraries | *ref. 37* |
| **Coverage of chromosomes 1–22** | 0.10× | about 0.1× in low-pass copy-number studies | *refs. 31, 32* |
| **Median fragment length** | 106 bp | 79–124 bp in the same eight libraries | *ref. 37* |
| **MAPD, 50 kb bins** | 0.24 | median 0.19 (median absolute deviation 0.02) in a cohort of 187 FFPE tumors at a median coverage of 0.1× | *ref. 32* |

$n = 1$ library. FFPE, formalin-fixed paraffin-embedded; MAPD, median absolute pairwise difference.

### Methods S1: Stitching parameters and per-contour records, related to STAR Methods

#### Stitching registration parameters

The values below complete the stitching and pixel-size calibration summarized in STAR Methods. Seam registration compared a 160 pixel (px) band centered in the nominal 220 px overlap of each adjacent tile pair. Seams were retained only above a peak-to-sidelobe ratio of 10. Tile positions were solved jointly by minimizing weighted seam residuals under a robust loss with a 1 px knee, together with a weak neighboring-tile smoothness term and a soft centroid constraint that fixes the global translation. Per-axis pixel sizes were taken from the column magnitudes of the fitted pixel-to-stage matrix. The reported scalar is their geometric mean. A scan was rejected and reverted to the nominal grid when the fitted camera-to-stage rotation exceeded 0.15° or the $x/y$ anisotropy departed from unity by more than 1%. Tiles were reordered out of the snake-pattern acquisition sequence before placement, with a row flip applied according to the recorded stage direction. A distortion field was fitted only when the median post-solve seam residual exceeded 0.5 $\mu$m. It was applied to coordinate output alone.

#### Per-contour records

Anubi, the instrument software, writes an alignment log and a collection record. One entry is added to the log for each pass of the pre-dissection alignment. Each entry lists every contour aligned in that pass with its applied $x$ and $y$ correction, the offset measured against its reference render, the confidence score, and the outcome of enhanced correlation coefficient refinement. Anubi adds one row to the collection record for each dissection attempt, with the destination well, the status (collected or failed), the laser settings, and the name and area of the contour. Blank wells are entered in the same record. The log values of the 20 contours in Figure 2C will be deposited with the figure source data.
